# “We don’t see things as they are, we see them as we are”: Acute Fatigue and the Roles of Interoception, Metacognition and Reward in Observational Predictions of Exertion

**DOI:** 10.64898/2026.11.27.769395

**Authors:** Vallilath M. V. Ramakrishnan, Siwan Iorwerth, Zuiko Arita, Joe Butler, Paul Mullins, Hans-Peter Kubis

## Abstract

Chronic fatigue can be debilitating with and without underlying diseases. An altered sensory outcome prediction for cognitive and physical actions may be central for the development and experience of chronic fatigue. In our recent observational study, participants with chronic fatigue revealed a significantly higher prediction bias of exertion than healthy participants. To investigate whether this altered prediction bias for exertion is a general cognitive principle of response to fatigue, we induced acute severe fatigue in healthy individuals (n=28) and assessed the prediction bias for exertion pre and post a time-to-exhaustion (TTE) trial. In addition, we implemented a sweet reward trial for investigating the sensitivity of prediction bias of exertion to rewards. Our randomized cross-over trial, with two conditions (sweet reward, neutral) and pre and post the TTE trial, measured prediction bias for exertion, and explored the influence of interoceptive awareness and metacognitive thoughts. Results show that prediction bias of exertion is significantly shifted to higher levels when perceiving high fatigue after TTE trial. Prediction bias of exertion was reduced by sweet rewards if the sweet reward was given in the first trial (interaction sequence x condition). Further analysis shows that interoceptive awareness as well as metacognitive thoughts mediated the levels of predictions of exertion, particularly in the fatigued state. Our results suggest that the cognitive process for predicting exertion level by observation is sensitive to acute fatigue, rewards, as well as learning. Our findings support theories emphasising an altered prediction of sensory outcomes for the development of chronic fatigue.

## 1. Introduction

Fatigue is related to a subjective experience of malaise and aversion to activity and/or objectively impaired physical and cognitive performance caused by former activities, diseases, or syndromes [1]. Chronic fatigue is defined as sustained periods of fatigue experienced for at least 6 months [2], often described as an overwhelming sense of tiredness, lack of energy, or feeling of exhaustion [3]. A recent meta-analysis estimated that about 10% of the adult general population is affected by chronic fatigue [4]. Many clinical conditions reveal a high incidence of chronic fatigue [5–7] while causes are suggested to be highly variable, arising from both physiological and psychological factors [8–11]. Several theories propose a large contribution of psychological mechanisms for the development and maintenance of chronic fatigue. The co-conditioning theory of chronic fatigue [12] proposes that chronic fatigue is caused by central sensitization and classical conditioning of central inhibition, which are initiated by repeated fatigue assaults during diseased states. Associative learning processes could facilitate the transition from short-term to chronic fatigue; fatigue becomes the conditioned response triggered by stimuli that formerly were paired with fatigue [13]. Furthermore, the metacognitive theory of dyshomeostasis proposes that chronic fatigue originates from a mismatch between cognitive predictions of sensory outcomes of actions and ascending sensory evidence; a process which then undermines individuals’ perceptions of control, mastery and self-efficacy for activity [14]. Concurrently, fatigue may result from a loss of confidence in anticipatory control over actions based on repeated prediction errors [15]. Furthermore, a contribution of effort-reward imbalance is proposed for cognitive fatigue [16]; a positive association of chronic fatigue with effort–reward imbalance is found in individuals with fatigue symptoms [17].

Based on former theories [12,14,15], an altered sensory outcome prediction for cognitive and physical actions may be central for the development and experience of chronic fatigue. However, when investigating alterations of effort/exertion predictions for actions, it is difficult to differentiate between physiological/neurological factors affecting central sensitization and learned/conditioned contributions [18,19]. However, an elevated effort/exertion rating during performed actions, i.e. exercise, is found in chronic fatigue when compared with healthy individuals [20,21]. In our recent study [22], we investigated the central prediction bias for physical efforts/exertion in a group of chronic fatigue sufferers and healthy individuals. Our new paradigm used observed actions (videos of exercising individuals performing at variable exertion levels) and participants were asked to predict the exertion level of the individuals shown in the videos. The paradigm aimed to avoid any afferent sensory feedback connected with planning and performing actions, as well as consciously integrating knowledge about own physical capability based on individual’s current state, which would happen if participants would perform actions or predict the exertion level for tasks of their own. The new paradigm should potentially reveal a general tendency for elevated effort/exertion prediction in participants with chronic fatigue. Indeed, our results show that individuals with chronic fatigue predicted significantly higher exertion levels on the Borg scale of exertion [23] than the control group at all levels of exertion levels reported by the exercising individuals in the video paradigm. In addition, the variance in exertion bias was predicted by chronic fatigue related health parameters (i.e., disability scores and fatigue scores) in the participants with chronic fatigue, which was not seen in the control group. Inferring a heightened level of exertion of an observed exercising individual might reveal a maladapted prediction of more negative sensory consequences for physical actions. This elevated exertion bias could be originated in periods of severe interoceptive assaults during diseased states resulting in learning/conditioning responses and negative metacognitive processes leading to experience of chronic fatigue as proposed [12,14]. However, conceptually, a mechanism which would lead to a heightened exertion bias in connection with chronic fatigue, should be also active in a transient manner in healthy individuals when facing an acute severe assault of negative interoceptive sensations i.e. severe fatigue/exhaustion. Finding this potential mechanism as being valid in healthy individuals would strengthen the theoretical framework of co-conditioning theory and metacognitive theory of dyshomeostasis for chronic fatigue [12,14]

Interoception can be defined as the process how the nervous system senses, integrates, interprets signals originating from within the body, mapping the body’s status on multiple internal parameter levels (as example temperature, nutrient levels, gases, and functional activity of distinct organs and tissues) with or without awareness [24]. Interoceptive signals are ultimately a projection of the integrity status of the body in relation to homeostasis and allostasis, and their awareness may play a distinct role in shaping self-awareness [25,26] Often, interoceptive signals may reach awareness if they are interpreted as threats but also can initiate involuntary, unconscious responses i.e. startle response [27]. Negative interoceptive sensations could be related, as an example, to pain which is clearly defined in its modality of sensory experience [28]. However, interoceptive sensory signals may also change in their valence (negative/positive) by the way they are processed and interpreted by the individual depending on their intensity and context, as well as former learning. As example, interoceptive signals (heartbeat, breathing) may be interpreted as a threat as seen in individuals during anxiety attacks [29,30]. Even a functional elevation of heart rate and breathing rate during exercise may lead to a negative interpretation arising as feeling of discomfort and result in a withdrawal from exercise [31]. Therefore, an individual interprets interoceptive signals on modality and intensity depending on sensitivity, learned responses, state, but also regarding their deviation from predicted values [32]. The importance of prediction errors of interoceptive signals is highlighted in the Embodied Predictive Interoception Coding model (EPIC) [32] suggesting that interoceptive experiences are based on comparisons of predictions of sensory signals with afferent sensory input, thereby aiming to minimize prediction errors. Dysfunction of interoceptive processing is now recognized as being an important component of mental health conditions [33]. In addition, chronic deviations from predicted interoceptive signals and inability to correct prediction errors are thought to be crucial for most of the proposed theoretical frameworks for chronic fatigue [32] but also proposed for other chronic illnesses like depression, chronic pain, and others [33]. Consequently, the individual’s way of interpreting interoceptive signals is likely to be linked to the individual’s predictions of sensory data with functional importance for the experience of a complex feeling states like fatigue and exhaustion.

There are various scales and questionnaires for measuring fatigue and interoception [34]. Fatigue is usually measured over longer time periods with the Fatigue Assessment Scale, a 10-item self-report scale assessing both physical and mental fatigue [34,35]. Items expressing the complexity of the various feelings conceptualized as fatigue for producing a score reflecting a level of fatigue, with scores above 35 revealing severe fatigue levels often seen in clinical populations with chronic fatigue [34]. However, acute state fatigue after physical activity can be measured using Rating of Fatigue (ROF), a Likert-type scale complemented by visual cartoons representing different fatigue states [36].

Measurement of interoception, which would naturally entail a wide range of sensory modalities, is usually restricted to sensory modalities which reaching awareness and being more accessible like heart rate, breathing, and gut depending on perceptions [33]. Interoceptive sensitivity is measured with Three Domains Interoceptive Sensations Questionnaire focussing on heartbeat, breathing and gut feelings [37], while the interoceptive awareness focusses on the strength of the valence components of interoceptive awareness with covering mainly negative valence question items [38].

According to the metacognitive theory of dyshomeostasis [14], a further level of processing interoceptive data can be on the metacognitive level. Metacognition is defined as the awareness of one’s cognitive processes [39]. Metacognition adds an observation level to the interpretation of prediction and sensory outcomes of actions and their success or failure in predicting future sensory events [14]. It is proposed that the metacognitive level could be relevant for loss of confidence and self-efficacy in conditions of chronic fatigue [14]. Metacognitive processes i.e., thoughts are measured via the Metacognition Questionnaire-30 (MCQ-30), a 30-item self-report questionnaire which mainly focused on the negative valence of metacognitive thoughts regarding performance and experience of physical and cognitive actions [40].

An effort-reward imbalance has been proposed as a contributing mechanism in chronic fatigue [16,22]. Supporting this proposition, higher levels of effort-reward imbalance have been reported in individuals with chronic fatigue symptoms [17]. Decisions for performing actions are often motivated by receiving future rewards [18] and rewards are an essential component for associative learning [41] . In relation to exertion and physical work (lever pressing etc.), sweet rewards are commonly used for conditioning in animal experiments [41]. However, evaluative conditioning performed with sweet rewards on exercise tasks in humans [42] with mouth rinse experiments using sweet liquids indicate an integration of sweet rewards in decision making and increasing motivation for physical performance [42]. An impaired reward-effort processing has been implicated in chronic fatigue [16].

As mentioned above, an elevated exertion bias in people with chronic fatigue could be originated in periods of severe interoceptive assaults during diseased states leading to experience of chronic fatigue based on mechanisms of learning/conditioning on interoceptive and metacognitive levels [12,14] Conceptually, a mechanism which would lead to a heightened exertion bias in chronic fatigue, could be also transiently involved in healthy individuals when an acute severe fatigue is experience (physical exhaustion).

Based on the theory of grounded cognition [43], which proposes that cognition uses simulations of sensory experiences of various modality for cognitive processes as well as memory, one would suggest that a task which let an individual judge on an exertion level of an observed individual would simulate interoceptive experiences in brain areas which are usually known to be involved with interoception and effort (i.e. insula and anterior cingulate cortex (ACC) [24]. Performing this simulation during judgement of exertion levels in our paradigm could be influenced by the own individual’s state if assaulted by severe fatigue. The EPIC model suggests in this situation that the prediction error regarding future sensory events is corrected by changing the model prediction of interoceptive signals in the near future [32]. Consequently, the shift of predictions towards fatigue related interoceptive signals should bias the judgment in our paradigm if the judgment involves simulations of interoceptive signals with brain areas acutely involved in interoceptive signal processing.

Based on former assumptions, our new study investigated the influence of a time-to-exhaustion exercise trial with and without sweet reward on prediction bias for observed exertion in healthy individuals. Twenty-eight (28) healthy individuals performed two counterbalanced randomized time-to-exhaustion trials on a cycle ergometer. The neutral trial involved the constant application of a neutral fluid onto the tongue of participants during the performance of the video paradigm, while the sweet trial involved the application of sweet fluid onto the tongue of participants via an infusion pump system [42]. Prediction bias of exertion was measured before and directly after the exercise trial via the video paradigm [22]. In addition, state fatigue, rate of exertion, and heart rate was measured. Moreover, fatigue (FAS) [34], interoceptive intensity [37] and interoceptive awareness [38], and metacognitive thoughts [40], as well as body characteristics were assessed.

Our first hypothesis assumed that the time-to-exhaustion trial would lead to severe fatigue and would increase predicted exertion levels of the observed individuals in the videos. If the bias of observed exertion is a meaningful measure for central prediction of exertion, a severe bout of acute fatigue should shift predictions of exertion towards higher levels which would be reflected in the increase of exertion bias for the observed tasks.

Our second hypothesis assumed that the trials with sweet fluid application would reduce the prediction in ratings of observed exertion levels. Sweet rewards should be integrated into the predictions for observed exertion together with interoceptive information with and without acute fatigue. The integration of rewards into evaluation should lead to lower levels in central prediction of exertion and consequently decrease in exertion bias for the observed tasks.

Our third hypothesis proposes that the levels of exertion bias and fatigue levels would both be influenced by how individuals self-report interoceptive awareness and metacognitive thoughts. A general tendency to experience negative interoceptive awareness and metacognitive thoughts should be associated with higher observed exertion bias and acute fatigue experience after exercise. The way an individual interprets interoceptive sensations and metacognitive observation should influence the level of exertion levels in predictions as well as the expressed level of acute fatigue.

## 2. Materials and Methods

### 2.1 Ethical Approval

Ethical approval for the study was granted by the ethics committee of the School Of Human and Behavioural Sciences, Bangor University (AREC Project ID: 578) and conducted in accordance with the principles of the Declaration of Helsinki. The individual shown in Figure 2 provided written consent for publication using PLOS consent form. The signed consent form is on file.

**Fig 1.**
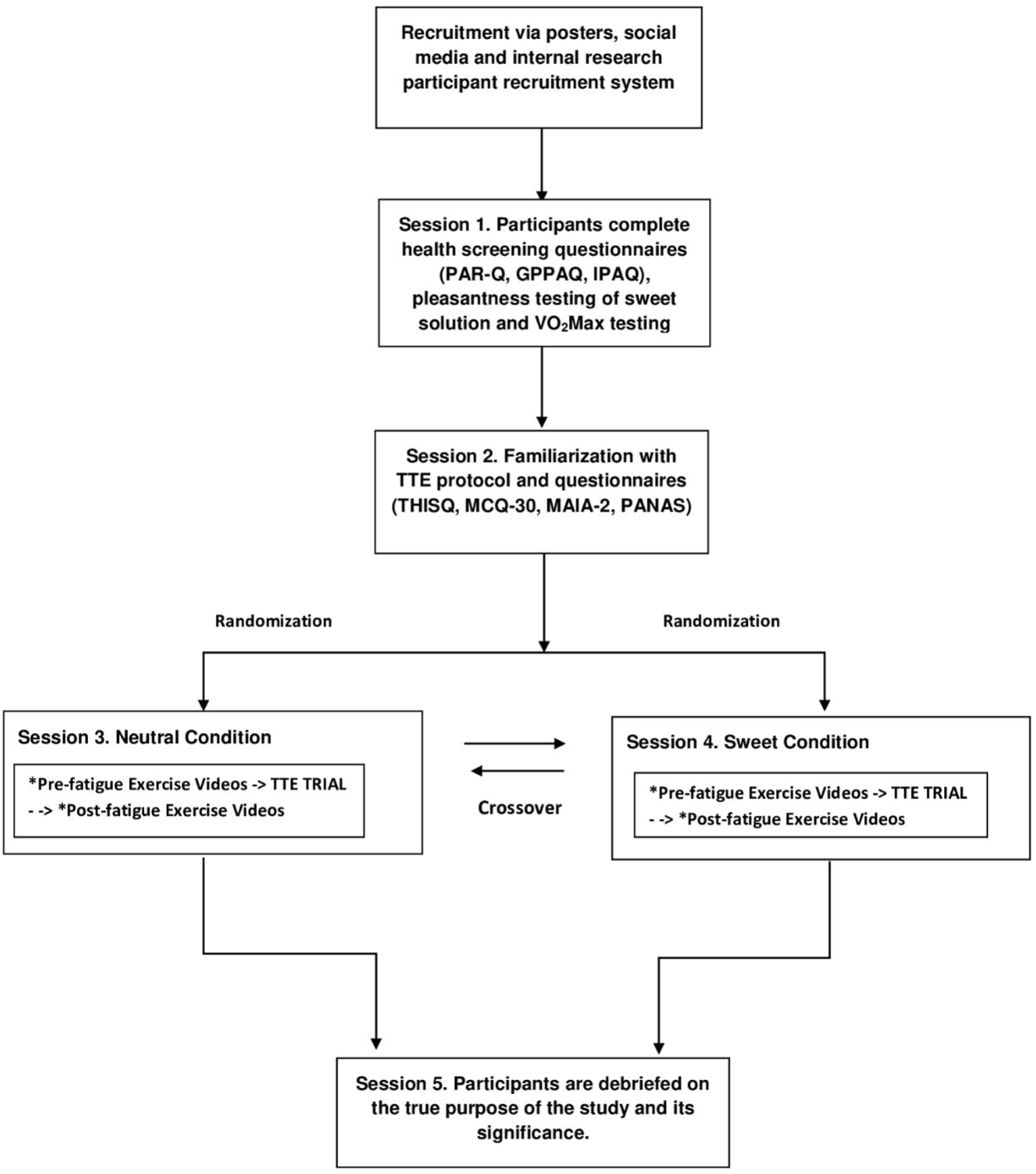
Flowchart depicting the study design and procedures across five sessions.

**Fig 2.**
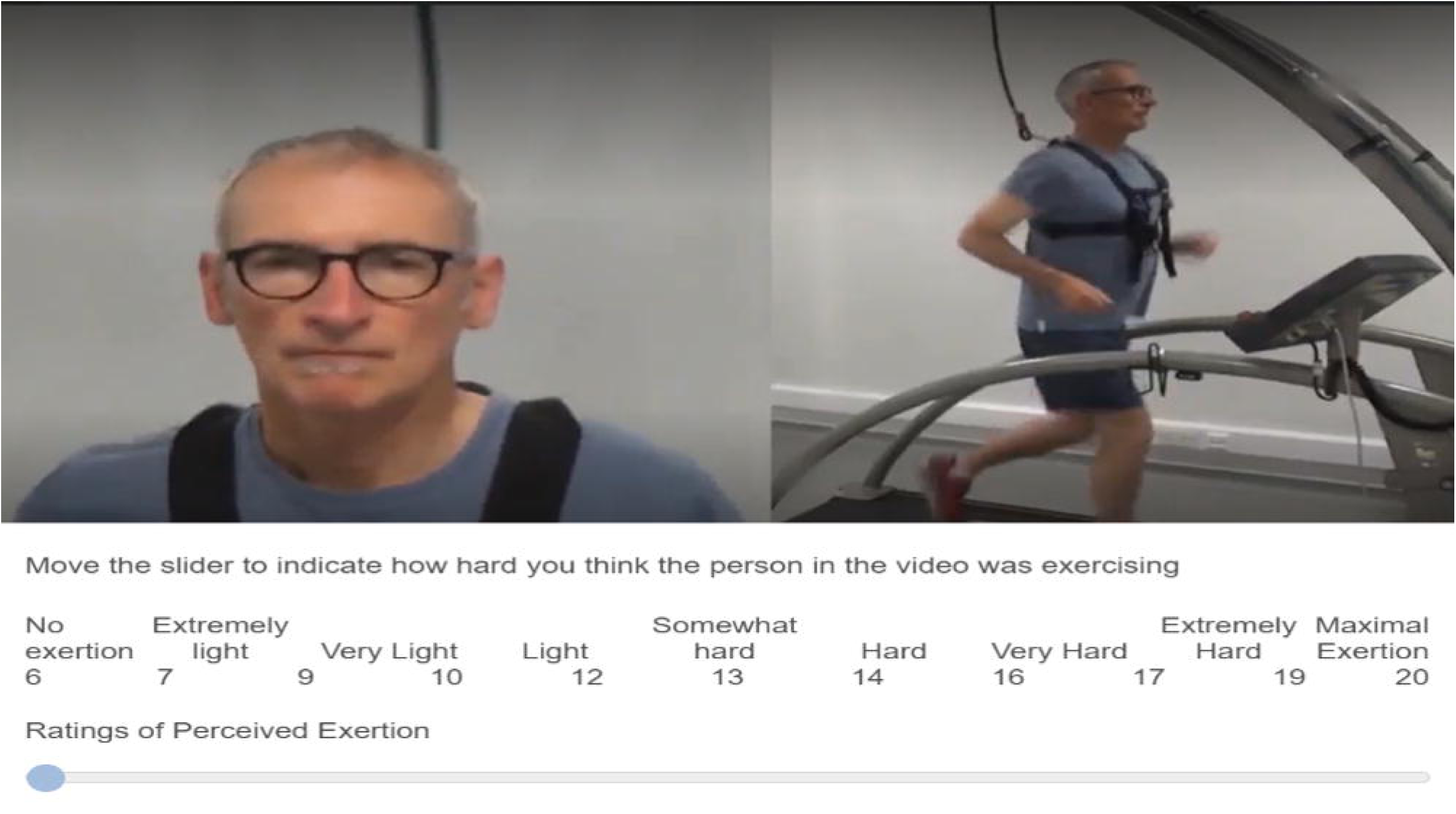
The interface for video snapshots and RPE ratings utilized in the observational exertion task is depicted here. The figure illustrates the video paradigm implemented in our study. It features two frames of the male author (H.P.K) running on a treadmill, which were part of the observational exertion task. The experiment involved five distinct subjects (three males and two females) running at various speeds to capture the videos. The author H.P.K consented to being identifiable in the publication. The left panel provides a frontal view to capture facial expressions, while the right panel offers a lateral view for evaluating gait and body movements during treadmill exercise. Beneath the video frame is the Ratings of Perceived Exertion (RPE) interface, which participants used to indicate their perception of how hard the individual in the video was exercising. The RPE was measured on a Borg scale that ranges from 6 (’No exertion at all’) to 20 (’Maximal exertion’). After each video, participants adjusted a slider to record their perceived exertion estimate.

Ethical approval was granted on 11/02/2025. Data collection commenced on 12/03/2025 and finished on 31/07/2025.

### 2.2 Participants

The sample size for the study was determined using G*Power 3.1.9.7 software, with a focus on detecting a moderate effect size for the primary outcome (RPE bias). The sample size was calculated based on our former study [22] using between groups (chronic fatigue versus healthy) effect size (Cohen’s d = 0.48) of the RPE bias measured with the same video paradigm as used in this study.

Based on this estimate, we used the F-test option in G*Power (ANOVA: Repeated Measures: within factors) modelling the within-subject effect to Time (pre- vs post-fatigue). With an alpha level (α) set to 0.05 and statistical power (1-β) set to 0.95, the analysis indicated a minimum required sample size of 18 participants. To allow for potential attrition, 28 participants were recruited.

Twenty-eight healthy adults (16 males, 12 females) were recruited from Bangor University and the surrounding community via internal research advertisements, social media posts, and direct outreach on campus. Initially, all volunteers were provided with the Participant Information Sheet, which outlined the study aims, what participation would entail, potential risks and benefits and how the data would be used. Written informed consent was obtained in person from all participants before any study procedures or testing commenced. Participants were given the opportunity to ask questions before providing consent.

All participants completed the Physical Activity Readiness Questionnaire (PAR-Q), the General Practice Physical Activity Questionnaire baseline (GPPAQ) and the International Physical Activity Questionnaire (IPAQ) to assess eligibility and safety for exercise testing. **Inclusion criteria**: healthy male and female subjects, aged ≥18 years were eligible for participation. **Exclusion criteria**: a clinical diagnosis of chronic fatigue, any contraindications to vigorous exercise testing, previous injuries that could impair participation or acute illnesses.

As a reimbursement of participants’ time, those who completed all five sessions received a £50 voucher.

### 2.3 Design and Procedure

The study utilized a within-subjects, randomized crossover design conducted over five laboratory sessions, each with a duration of between 40 to 60 minutes. To maintain data integrity and validity, the exact purpose of the study was concealed until the debriefing phase, and subjects were introduced to a simplified study, titled (“The Moderating Role of Prior Sweet Taste Experience on Exercise Perception and Judgments”) to reduce bias. Participants were debriefed and informed about the true study aims in the fifth session.

#### Session 1 – Baseline & Fitness Testing

Participants were informed about the study in written (before session1) and verbal form (session1). Details on session procedures, exercise requirements and safety precautions were reiterated upon arrival. After an opportunity to ask questions and explanations given, written informed consent was obtained.

Participants were given prior instructions to arrive for testing at the lab well-rested, avoid caffeine, alcohol, or strenuous exercise for 24 hours prior to testing, and to leave window of 3-4 hours post their last meal before their scheduled session.

Participants filled pre-screening forms (PAR-Q, IPAQ, GPPAQ) for assessing eligibility for taking part in a cardiovascular fitness (CVF) assessment utilizing an incremental ramp VO _MAX_ protocol on a cycle ergometer which also included the estimation of Peak Power Output (PPO). Additionally, a pleasantness evaluation was completed by participants for a sweet cordial solution dispensed at 2 ml/min onto the tongue of the participant using a programmable syringe pump (NE-4000, New Era). Pleasantness was rated on a scale from 1 (very unpleasant) to 7 (very pleasant) (*M* = 5.11 *SD* = 1.07).

#### Session 2 – Questionnaires and Familiarization

Participants filled out self-report questionnaires: THISQ, MCQ-30, MAIA-2, FAS, and PANAS (see Measures). In the next step, participants were familiarized with the Time-to-Exhaustion (TTE) protocol, performed at 76% of PPO. Heart Rate (HR) and Ratings of Perceived Exertion (RPE) (6-20 scale) [44] were recorded every minute. The familiarization session was designed to ensure that participants were well-acquainted with the protocol.

#### Sessions 3 & 4 – Experimental Trials

Participants performed these trials under two experimental conditions (sweet vs. neutral), randomized and counterbalanced; one week apart. Each condition included:

1. **Pre-Fatigue Exercise Videos:** Participants observed a randomized set of videos that depicted individuals (male and female) running on a treadmill at different speeds and then rated the RPE of the observed individuals (details in Measures) [22] while they received either a sweet (cordial) or neutral (electrolyte) solution using the NE-4000 programmable pump syringe pump. The rate of fluid delivery was fixed at 2ml/min [42,45].
2. **Time-to-Exhaustion (TTE) Trial**: This was conducted at 76% of the participants’ PPO (determined during the VO_2max_ test-Session1). Following a standardized warm-up at 50W for 5 minutes, participants cycled until subjective exhaustion (details see Measures). Heart Rate and RPE was monitored every minute using a Polar Heart Rate monitor and the BORG RPE (6-20) scale [44]. Ratings of Fatigue (ROF) [36] were collected both pre and post the TTE trial.
3. **Post-Fatigue Exercise Videos:** Post the TTE trial, a second set of non-repeating set of exercise videos was presented to the participants, who rated the RPE again, under the same fluid delivery condition, thereby ensuring task novelty and minimizing the potential for learning and memory effects.

#### Session 5 – Debriefing

A debrief document was given to the participants that outlined the actual objectives of the study (i.e., the interaction between sweet reward and fatigue on the perception of effort by observation in others). Following this, participants were informed that they had the right to demand withdrawal of their data from the study, if they felt uncomfortable with this deception.

### 2.4 Measures

#### 2.4.1 Observational RPE paradigm

The Observational Ratings of Perceived Exertion (RPE) were measured using videos that were embedded on Qualtrics used in our previous study [22]. These videos were produced by filming five healthy volunteers who differed in fitness levels, age, gender and ethnicity running on a treadmill at different intensities (4 km/h, 8 km/h, 10 km/h, 12 km/h, 14 km/h). Each intensity was presented as a speed block in our video paradigm. Participants did not have any information about the speeds at which the volunteers in the videos were running.

For each participant, the order of the speed blocks as well as the order of the videos within each speed block was randomized so that participants did not experience a fixed progression of running speeds nor a predictable video sequence.

The videos simultaneously displayed two camera views of the exercising individual: a front facing view that captured facial expressions and a side view that captured body movement (see Fig. 2). For the experiment two sets of videos were created, Set A and Set B. Set A had a set of 12 videos and Set B has 13 videos (total 25 videos). Each video duration had a duration of 30 seconds. SET A was presented before the Time to Exhaustion (TTE) trial and Set B after the TTE trial. Every exercising person in the videos appeared at more than one intensity level across the two sets, but none of the videos was repeated over the two sets (A and B) making sure that participants did not encounter the same individual performing the same workload twice. This arrangement was implemented to minimize potential memory effects on RPE ratings. Characteristics of the volunteers are in Table 1 and 2 below.

**Table 1.** Characteristics of video recording volunteers.

| **Subject** | **Age (yrs.)** | **Gender** | **Ethnicity** |
|---|---|---|---|
| **Subject1** | 25 | Male | White |
| **Subject2** | 42 | Male | White |
| **Subject3** | 59 | Male | White |
| **Subject4** | 25 | Female | Arab (Other) |
| **Subject5** | 23 | Female | White |

**Table 2.** Ratings of Perceived Exertion (RPE), heart rate (HR) and HR per Speed of video recording volunteers.

| **Speed** | **Subject1** |  | **Subject2** |  | **Subject3** |  | **Subject4** |  | **Subject5** |  |
|  | **RPE** | **HR** | **RPE** | **HR** | **RPE** | **HR** | **RPE** | **HR** | **RPE** | **HR** |
|---|---|---|---|---|---|---|---|---|---|---|
| **4 km/h** | 6 | 87 | 7 | 80 | 6 | 64 | 6 | 100 | 6 | 95 |
| **8 km/h** | 8 | 150 | 9 | 128 | 8 | 111 | 10 | 162 | 7 | 143 |
| **10 km/h** | 12 | 175 | 10 | 157 | 10 | 125 | 12 | 174 | 11 | 162 |
| **12 km/h** | 14 | 193 | 12 | 169 | 12 | 138 | 16 | 189 | 14 | 178 |
| **14 km/h** | 18 | 201 | 15 | 180 | 14 | 150 | 20 | 195 | 19 | 189 |
| **HR per Speed (bpm/km/h)** |  |  |  |  |  |  |  |  |  |  |
|  | 49.24 |  | 44.27 |  | 35.67 |  | 72.87 |  | 62.13 |  |

Following the introduction to the Rating of Perceived Exertion (RPE) 6-20 scale and the anchoring of the scores (6 = “no exertion at all“; 20 = “maximal exertion”), participants observed each video clip and were asked to rate the level of effort/exhaustion (RPE score) they thought the individual in the video was experiencing. The RPE score was determined using a built-in on-screen slider that showcased the anchor points and the scores on a Visual Analog Scale (VAS) going from RPE 6-20 (see Fig 2.). Participants could move the slider to set the RPE score only after viewing the entire video and could proceed to the subsequent video only after positioning the slider to reflect the RPE score for the current video. By default, the slider was set at RPE 6 at beginning of all videos. Video paradigms with prediction of RPEs were performed both before and after each Time to Exhaustion trial.

The RPE scores provided by the participants after watching the videos is referred to as ‘predicted RPE’. The RPE scores provided by the volunteers exercising in the videos is referred to as ‘experienced RPE’. RPE bias is calculated by subtracting experienced RPE from the predicted RPE, as shown in the equation below: -

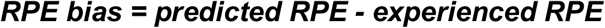

Each participant completed both experimental conditions; sweet and neutral in two separate trials with the condition order randomized and the trials separated by at least 7 days. Depending on the assigned condition, either 60 ml of a sweet solution (Belvoir Orange Cordial, UK) or the same volume of a neutral solution (electrolyte solution, bulkpowders.com) was delivered via a single barrel mouthpiece onto the tongue/oral cavity of the participant at a fixed flow rate of 2ml.min^−1^ administered using a New Era programmable syringe pump (Model NE-4000, New Era Pump Systems, NY) operated manually by the researcher.

Fluid delivery commenced with at the onset of Pre-fatigue Exercise video task and continued until the completion of the video set. Delivery was paused during the TTE task and resumed when participants returned for the Post-fatigue Exercise video task. For both conditions the flow rate was fixed at 2ml.min^−1^, which falls within the range of normal stimulated saliva flow rate in adults (1-3 ml.min^−1^) [45], to minimize swallowing during video observation.

#### 2.4.2 Cardiorespiratory Fitness (VO_2max_)

Cardiorespiratory fitness was assessed using a graded, incremental cycling protocol performed to volitional exhaustion [46] on a calibrated electronically braked Lode Excalibur Sport ergometer (Lode, Groningen, Netherlands). The test also yielded each participant’s Peak Power Output (PPO), which was used to set the workloads for the subsequent Time-to-Exhaustion (TTE) trials.

Before commencing testing, participants were familiarized with the Borg 6-20 RPE scale with standard verbal instructions on anchor points (6 = “no exertion” to 20 = “Maximal exertion”) [44]. After this, they were fitted with a Rudolph mask connected to the Metalyzer 3B Cortex system (Cortex Biophysik, Leipzig, Germany) calibrated for breath-by-breath respiratory gas analysis. A Polar H10 heart rate monitor (Polar, Kempele, Finland) was used for continuous HR monitoring.

Testing commenced with a 5-minute warm-up at 50 W followed by the incremental ramp protocol. The starting workload of the protocol was set at 75 W. and the resistance increased by 25 W in 2-minute increments until volitional exhaustion. HR and RPE were recorded in the final 10 seconds of stage of the protocol.

The test continues until one of the following termination criteria was met: 1) a plateau in VO despite an increase in workload 2) cadence dropping >10 rpm below target for >10 seconds, or 3) the participant reached volitional exhaustion (was unable to continue) [46]

VO_2max_ was defined as the highest 30-second average of oxygen consumption attained during the test. PPO was defined as the highest power output attained at final stage, recorded to the nearest 1 W.

#### 2.4.3 Time to Exhaustion (TTE) Trial

The TTE protocol was conducted on a cycle ergometer equipped with electronic brakes, set at 76% of each participant’s Peak Power Output (PPO) [47], which was established during the VO Max assessment. Participants completed a 5-minute warm-up at 50 W before transitioning into the set workload. Cadence during workload was set within the 60–80 rpm range, consistent with the cadence maintained during the VO Max assessment. If the cadence deviated from this specified range, a 10-second countdown would commence. Failure to return to the acceptable range within this time frame would lead to the termination of the trial [48]. Time to Exhaustion was operationally defined as the point where participants voluntarily terminated exercise due to their perceived inability to continue [46].

During the trial, Ratings of Perceived Exertion (RPE) and heart rate were recorded every minute using a Polar heart rate monitor (Polar, Kempele, Finland). Ratings of Fatigue (ROF) ratings were collected immediately before and after the TTE trial to quantify changes in subjective fatigue. No motivational feedback or encouragement was offered throughout the process. The TTE trials were performed on a cycle ergometer for avoiding modality specific learning which might be transferred to the video paradigm which was performed on a treadmill.

#### 2.4.4 Ratings of Perceived Exertion

The perceived effort was measured using the Borg 6–20 Rating of Perceived Exertion (RPE) scale [44]. Participants were given standardized instructions along with anchor points before the testing commenced: a score of 6 indicated “no exertion at all,” while a score of 20 represented “maximal exertion“[23]. RPE was documented at specified intervals during graded exercise and throughout the Time to Exhaustion (TTE) trials, as well as during observational tasks where participants estimated RPE for individuals depicted in the videos.

#### 2.4.5 Rating of Fatigue Scale

Fatigue was evaluated using the single-item Rating of Fatigue (ROF) scale, which is an 11-point scale (0–10) specifically designed to monitor perceived fatigue in various contexts, including exercise, recovery, and daily activities. It shows robust face validity (η^2^ = 0.05), convergent (η^2^ = 0.995) and discriminant validity (η^2^ = 0.999) during ramped cycling to exhaustion and subsequent recovery [36]

The scale was administered directly before and after the TTE trial to quantify changes in state fatigue across the session. Participants were presented with the scale that included both textual and diagrammatic anchors; a score of 0 represented “not fatigued at all,” while a score of 10 denoted “total fatigue/exhaustion—nothing left.” and instructed to select the number that best reflected their current level of perceived fatigue.

#### 2.4.6 Fatigue Assessment Scale (FAS)

The FAS is a 10-item self-report scale that evaluates fatigue symptoms, comprising two 5-item subscales assessing physical and mental fatigue [34,35]

Items were rated on a 5-point Likert scale (1 = “never” to 5 = “always”), with items 4 and 10 reverse-scored before analysis. Subscale scores and a total fatigue score were calculated by adding the relevant items, with higher scores indicating greater fatigue i.e. (scores < 22 indicate normal fatigue levels; scores between 22-34 indicate mild-moderate fatigue; scores ≥ 35 indicate severe fatigue) [35]

The FAS shows strong internal consistency (Cronbach’s alpha 0.9) and is widely used to assess fatigue levels in chronic disease [34,49].

In the present sample, Cronbach’s alpha was 0.63 for physical fatigue, 0.55 for mental fatigue and 0.66 for the total fatigue score.

#### 2.4.7 Multidimensional Assessment of Interoceptive Awareness, Version 2 (MAIA-2)

The MAIA-2 is a 37-item self-report instrument that evaluates eight aspects of interoceptive awareness: Noticing, Not-Distracting, Not-Worrying, Attention Regulation, Emotional Awareness, Self-Regulation, Body Listening, and Trusting [38]. Items are rated on 6-point Likert scale (0 = “never” to 5 = “always”) and the subscale scores are computed by adding relevant items, with higher values indicating higher interoceptive awareness.

MAIA-2 shows good internal consistency in healthy adults with (Cronbach alpha: 0.67-0.89) [50]. Cronbach’s alpha for the eight subscales in our sample is: Noticing (α = .57), Not-Distracting (α = .86), Not-Worrying (α = .50), Attention Regulation (α = .80), Emotional Awareness (α = .58), Self-Regulation (α = .88), Body Listening (α = .79), and Trusting (α = .88)

#### 2.4.8 Positive and Negative Affect Schedule (PANAS)

The PANAS is a 20-item self-report scale divided into two 10-item subscales assessing Positive Affect (PA) and Negative Affect (NA) [51]. Participants rated each item descriptor on a 5-point Likert scale (1 = “very slightly or not at all” to 5 = “extremely”). Subscale scores were calculated by adding their respective items and range between 10 to 50 for each subscale, with higher scores indicating greater levels of positive or negative affect. Cronbach’s alpha in our study was 0.77 for Positive Affect and 0.82 for Negative Affect.

#### 2.4.9 Metacognitions Questionnaire–30 (MCQ-30)

Metacognitions Questionnaire–30 (MCQ-30) is a 30—item self-report measure that looks at five metacognitive domains: Positive Beliefs about Worry, Negative Beliefs about Uncontrollability and Danger, Cognitive Confidence, Need to Control Thoughts, and Cognitive Self-Consciousness [40]. Items are rated on a 4-point Likert scale (1 = “do not agree” to 4 = “agree very much”) and subscale scores are calculated by adding relevant items, with higher scores indicating more unhelpful and maladaptive metacognitive beliefs.

The MCQ-30 shows strong internal consistency (Cronbach’s alpha: 0.70-0.95) when used for self-reported assessment of metacognitive beliefs in at-risk mental states [52]. Cronbach’s alpha values for the five domains in our sample are: Positive Beliefs about Worry (α = .83), Negative Beliefs about Uncontrollability and Danger (α = .80), Lack of Cognitive Confidence (α = .78), Need to Control Thoughts (α = .77), and Cognitive Self-Consciousness (α = .73).

#### 2.4.10 Three-Domain Interoceptive Sensations Questionnaire (THISQ)

THISQ evaluates self-reported perception of cardiorespiratory activation, deactivation, and gastroesophageal sensations [37]. It contains 18 items rated on a 5-point Likert scale (1–5), with subscale scores calculated by summing their respective items. Only the cardiorespiratory activation and deactivation subscales were used for our study. THISQ shows strong internal consistency (Cronbach alpha 0.76; 0.72) for activation and deactivation respectively [37]. In the present study, Cronbach alpha 0.66 for activation and 0.73 for deactivation.

### 2.5 Statistical Analysis

Linear mixed-effects models (LMMs) were used to analyse repeated-measures data concerning ratings of fatigue (ROF) and observational ratings of perceived exertion (RPE) bias. LMMs were chosen because of the repeated measures nature of the data, which includes several observations nested within participants across time points, speeds, and trial conditions. This structure leads to non-independent observations and intra-correlations among individuals.

All models were estimated using restricted maximum likelihood (REML) in Statistical Package for Social Sciences (SPSS) version 27 (IBM Corp., Armonk, NY). For the analysis of ROF, the model included fixed effects for Time (pre- vs post-TTE trial), Trial (sweet vs neutral), and their interaction (Time × Trial). A random intercept for participants was included to account for between-subject variability.

Observational RPE bias was analysed using a more detailed model. The fixed effects comprised Time (pre- vs post-TTE trial), Speed (4, 8, 10, 12, and 14 km/h), Trial (sweet vs neutral), and Sequence (the order of trial administration), including all interaction terms. The random effects featured a participant-specific intercept and a random slope for Time to address individual variations in fatigue-related changes. An unstructured covariance matrix was established at the participant level to provide maximum flexibility in modelling within-subject correlations.

The effects of the model were evaluated using F-tests, with significance set at p < .05. In cases where significant interactions were identified, follow-up comparisons were performed using estimated marginal means, with Bonferroni correction to account for multiple comparisons.

Partial Least Squares (PLS) regression was used to examine the predictors of observational effort bias, fatigue ratings and the Time To Exhaustion. PLS was selected due to the modest sample size (n=28) and the inclusion of multiple inter-related predictors including interoceptive awareness indices, metacognitive measures, cardiovascular activation and de-activation sensitivity, fatigue dynamics and running speed. Speed was treated as a categorical predictor variable with five distinct levels (4, 8, 10, 12, and 14 km/h) and encoded using k–1 dummy variables, with the 14 km/h condition acting as the reference category. This approach prevented redundancy in the predictor matrix and allowed the contribution of each speed level to be interpreted relative to the highest intensity condition. Importantly, the 14 km/h condition is included in the analysis, serving as the baseline for comparison against the other levels. Given the potential for multicollinearity between these measures, PLS provides a robust approach by extracting latent components that maximize covariance between predictor variables and the outcome.

Separate PLS models were conducted for Pre-Bias, Post-Bias, Pre-ROF, Post-ROF and Time to Exhaustion. Five latent components were retained in each model based on cumulative explained variance and model interpretability. Model performance was determined using cumulative coefficient of determination (R^2^) and adjusted R^2^. Variable Importance in Projection (VIP) were calculated to assess the relative contribution of each predictor, with values > 1 indicative of substantial influence on the outcome.

To assess the inferential significance of the latent components extracted from the PLSR models, component scores of the retained latent factors were entered into multiple linear regression models. Regression coefficients (B), *t*-statistics and p-values were determined using 5,000 bootstrap resamples. This procedure was adopted because PLSR is primarily a predictive and dimensionality reduction technique and does not provide conventional inferential statistics to evaluate the significance of the latent components. Bootstrap resampling was used to obtain robust parameter estimates and significance tests for the latent structures identified by the PLSR models.

To compare the latent structures obtained from the PLS models, a similarity analysis based on permutations was performed on the loading vectors linked to the primary latent component in both the Pre- and Post-Bias conditions. Observed similarity between the conditions was measured using a Pearson correlation coefficient.

To determine if the observed similarity differed from chance, a permutation procedure was executed in R [53]. One loading vector was randomly permuted while other was held constant, and the correlation between the permuted and original vectors was calculated. This procedure was repeated 10,000 times to create a null distribution of similarity values, under the assumption that the loading vectors of the first latent component were unrelated between conditions. The observed similarity was then compared against this distribution, and a p-value was calculated as the proportion of permuted correlations that were equal to or greater than the observed value. ChatGPT (OpenAI) was used to assist in the development of R code for a permutation-based comparison of the Pre-Bias and Post-Bias latent loading structures, an inferential analysis not available in SPSS. The code and all the resulting outputs were reviewed by the authors. Where the code reproduced the analysis also conducted in SPSS, the outputs agreed to at least three decimal places.

## 3. Results

### 3.1 Baseline participant characteristics and psychometric measures

#### 3.1.1 Anthropometric measures

A total of twenty-eight healthy adults (16 males, 12 females; White British; 46.4%) participated in the study (Age: *M* = 23.71, *SD* = 4.32; BMI: *M* = 23.42, *SD* = 3.18). The average BMI values were within the normal-weight range at the group level, while aerobic fitness was categorized as lower-to-moderate, which is typical for recreationally active young adults (VO max: *M* = 36.50 ml·kg^⁻¹^·min^⁻¹^, *SD* = 8.60; Peak Power Output: *M* = 149.96 W, *SD* = 46.63;). The IPAQ reported that most of the participants (92.9%) reported a high/vigorous level of physical activity (See Table 3).

**Table 3.** Baseline anthropometric measures (*N* = 28)

|  | **M±SD** | **Min.** | **Max.** |
|---|---|---|---|
| **Age (years)** | 23.71 ± 4.38 | 19 | 33 |
| **Sex** | (Males *n*=16; females *n*=12 57.1%; 42.9%) |  |  |
| **Ethnicity** | (White British *n*=13; 46.4%), (Mixed *n*=11; 39.3%), (Asian *n*=3; 10.7%), (African Black *n*=1; 3.6%) |  |  |
| **BMI** | 23.42 ± 3.22 | 18.05 | 30.39 |
| **VO<sub>2max</sub> (ml/kg/min)** | 36.54±8.69 | 23 | 53 |
| **IPAQ** | High = 26; Moderate = 2 |  |  |

**BMI -> Body Mass Index**
**V0_2_max -> Cardiorespiratory fitness**
**IPAQ -> International Physical Activity Questionnaire**

#### 3.1.2 Psychometric Measures

The Positive and Negative Affect Schedule (PANAS) reported an average score of 32.67 (*SD* = 5.98) for positive affect and 19.64 (*SD* = 6.30) for negative affect. Relative to normative data, these values corresponded to the 52nd percentile and 78th percentile respectively, suggesting a positive affect and a slightly elevated negative affect but within the non-clinical range [51]. *BIS/BAS* scores: BAS Drive: 8.39 (*SD* = 2.43), BAS Fun-Seeking: 7.96 (*SD* = 1.79), BAS Reward Responsiveness: 7.96 (*SD* = 1.92) and BIS: 14.93 (*SD* = 3.74). This suggests a balanced behavioural profile characterized by moderate motivation for approach and low to average levels of inhibition, which aligns with the values documented for healthy adults [54] (see Table 4).

**Table 4.** Descriptive Statistics for Baseline Psychological and Interoceptive Measures (N = 28)

|  | **M±SD** | **Min.** | **Max.** |
|---|---|---|---|
| **PANAS (Positive)** | 32.68±6.08 | 19.00 | 45.00 |
| **PANAS (Negative)** | 19.64±6.41 | 12.00 | 35.00 |
| **BAS (Drive)** | 8.39±2.47 | 4.00 | 13.00 |
| **BAS (Fun-Seeking)** | 7.96±1.82 | 4.00 | 10.00 |
| **BAS (Reward Responsiveness)** | 7.96±1.95 | 5.00 | 13.00 |
| **BIS** | 14.93±3.80 | 8.00 | 24.00 |
| **FAS** |  |  |  |
| **FAS (Total)** | 22.32 ± 4.24 | 16.00 | 32.00 |
| **FAS (Physical)** | 11.61 ± 2.75 | 7.00 | 17.00 |
| **FAS (Mental)** | 10.71 ± 2.52 | 7.00 | 16.00 |
| **MAIA** |  |  |  |
| **Noticing** | 12.57±2.99 | 5.00 | 19.00 |
| **Not-Distracting** | 11.68±5.70 | 0.00 | 24.00 |
| **Not-Worrying** | 14.50±3.49 | 7.00 | 21.00 |
| **Attention Regulation** | 19.21±5.49 | 7.00 | 30.00 |
| **Emotional Awareness** | 16.46±3.77 | 9.00 | 24.00 |
| **Self-Regulation** | 10.96±4.86 | 2.00 | 20.00 |
| **Body Listening** | 6.07±3.13 | 0.00 | 11.00 |
| **Trust** | 10.82±3.32 | 1.00 | 15.00 |
| **MCQ-30** |  |  |  |
| **Positive Beliefs About Worry** | 12.25±3.73 | 6.00 | 21.00 |
| **Negative Beliefs (Uncontrollability)** | 13.07±4.08 | 6.00 | 23.00 |
| **Cognitive Self-Consciousness** | 17.07±3.47 | 9.00 | 24.00 |
| **Need to Control Thoughts** | 12.50±4.20 | 6.00 | 20.00 |
| **Lack of Cognitive Confidence** | 11.71±3.91 | 6.00 | 22.00 |
| **THISQ** |  |  |  |
| **Cardio-activation** | 21.54±5.39 | 11.00 | 27.00 |
| **Cardio-deactivation** | 21.93±3.85 | 15.00 | 29.00 |

**Positive and Negative Affect Schedule: scoring range of 10 to 50 for both the scales, with higher scores indicating higher levels of that effect**
**Behavioural Approach/ Inhibition Scales: higher scores indicating greater trait sensitivity for each system or subscale.**
**FAS -> Fatigue Assessment Scale; Range: ≤ 22 (no fatigue); > 22 (fatigue); >35 (severe fatigue)**
**MAIA -> Multidimensional Assessment of Interoceptive Awareness; Range: 0 (Never) to 5 (always); a higher score indicates greater interoceptive awareness in that subscale**
**MCQ-30-> Metacognitions Questionnaire; Range: 1 (Do not Agree) to 4 (Agree Very Much); a higher score indicates more unhelpful and maladaptive metacognitive beliefs**
**THISQ -> Three Domains Interoceptive Sensations Questionnaire; Range: 0 (Never) to 5 (Always); Higher subscale scores indicate a greater presence of those interoceptive sensations**

Baseline fatigue assessed using the Fatigue Assessment Scale (FAS) reported an average value of 22.37 (*SD* = 4.17) indicating mild to moderate levels of fatigue [34] (Table 4). MAIA-2 subscale scores were within normative ranges, with slightly lower than average values for Noticing, Not Distracting, Not-Worrying and Body Listening [38]. Interceptive sensation scores (THISQ) indicated similar levels of cardio-activation and cardio deactivation sensations in the present sample [37]. Metacognition subscale scores suggested moderate endorsement of metacognitive beliefs across domains [40] (See Table 4).

### 3.2 Overview of results structure

The results are presented in the way the measures were obtained. First, the outcomes related to fatigue manipulation (i.e. Time to Exhaustion and Ratings of Fatigue are reported). This is followed by analyses of the Observational RPE bias measured before and after the TTE task across reward/neutral conditions and running speeds. Finally Partial Least Squares Regression analyses are presented which examines the interoceptive, metacognitive, physiological and fatigue-related predictors of these outcomes.

### 3.3 TTE Task Outcomes

Three primary measures were recorded for each trial: (1) time to exhaustion (TTE), (2) ratings of fatigue (ROF); taken immediately before (pre) and after (post) each TTE trial, and (3) observational RPE from the video paradigm task.

The Time to Exhaustion (TTE) task was performed at 76% of the Peak Power Output (PPO) achieved during the VO_2max_ test. All participants reached volitional exhaustion, as evidenced by peak ratings of perceived exertion (RPE) that approached the upper limit of the Borg scale in both neutral (*M* = 19.41, *SD* = 0.97) and sweet (*M* = 19.11, *SD* = 1.55) trials. Similarly, peak heart rate values also indicated near-maximal cardiovascular strain in both conditions (neutral: *M* = 171.30, *SD* = 13.99; sweet: *M* = 165.63, *SD* = 31.88) (see Table 5).

**Table 5.**
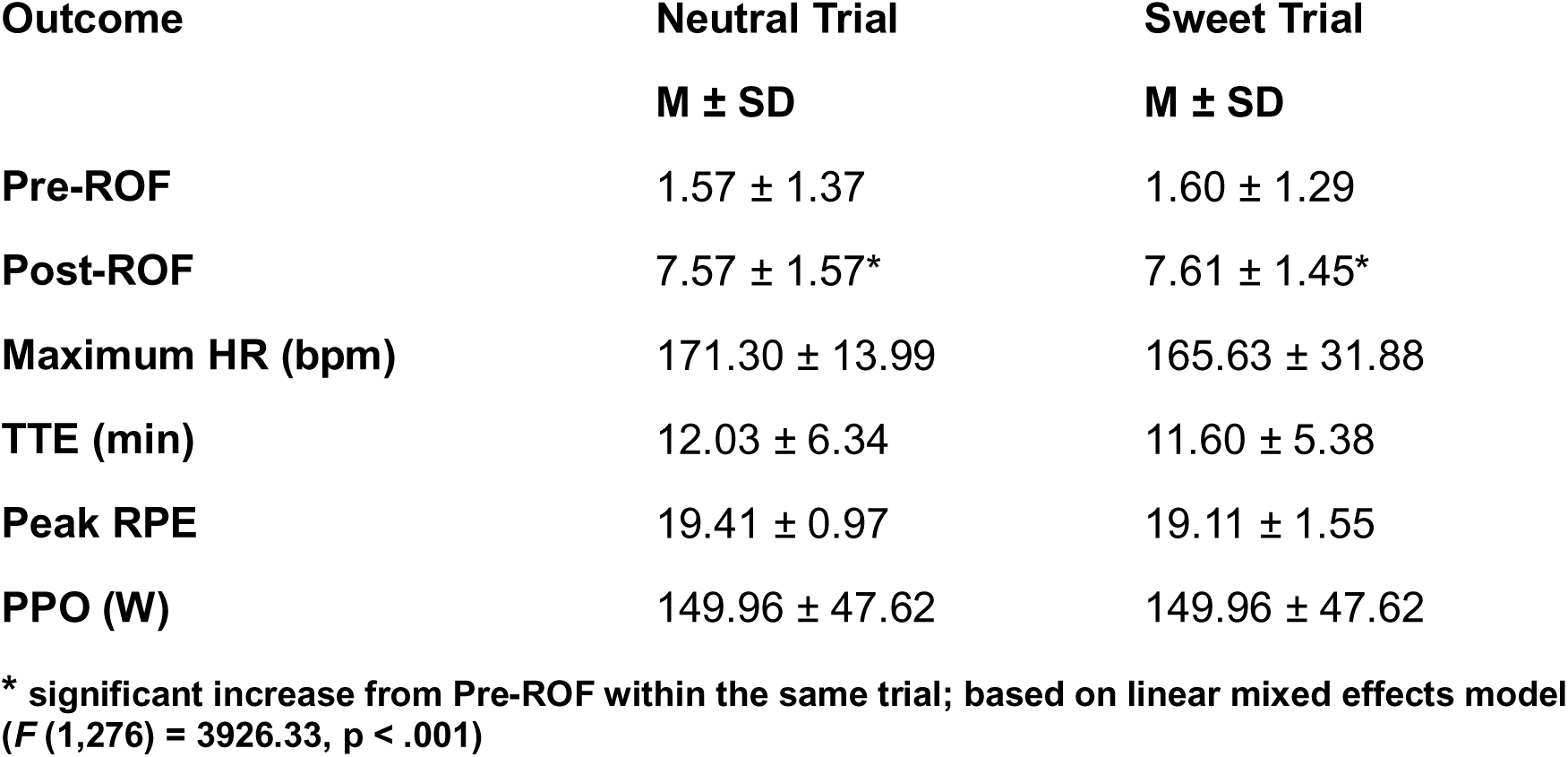
Ratings of Fatigue (ROF), maximum heart rate (HR), Time to Exhaustion (TTE) trials, Ratings of Perceived Exertion (RPE), Peak Power Output (PPO) achieved during the acute fatiguing task.

| **Outcome** | **Neutral Trial** | **Sweet Trial** |
|  | **M ± SD** | **M ± SD** |
|---|---|---|
| **Pre-ROF** | 1.57 ± 1.37 | 1.60 ± 1.29 |
| **Post-ROF** | 7.57 ± 1.57* | 7.61 ± 1.45* |
| **Maximum HR (bpm)** | 171.30 ± 13.99 | 165.63 ± 31.88 |
| **TTE (min)** | 12.03 ± 6.34 | 11.60 ± 5.38 |
| **Peak RPE** | 19.41 ± 0.97 | 19.11 ± 1.55 |
| **PPO (W)** | 149.96 ± 47.62 | 149.96 ± 47.62 |

**\* significant increase from Pre-ROF within the same trial; based on linear mixed effects model (*F* (1,276) = 3926.33, p < .001)**

The TTE Task duration, peak heart rate and RPE across neutral and sweet conditions were analysed using paired samples *t*-tests. TTE duration did not differ between conditions (neutral: *M* = 12.03, *SD* = 6.34, sweet: *M* = 11.60, *SD* = 5.38), *t* (27) = 0.565, p = .577. Peak heart rate and RPE achieved during the TTE task did not differ between conditions (p = .386 and p = .147) (see Table 5).

To examine whether the TTE task had the intended effect on subjective fatigue, ratings of fatigue (ROF) were analysed using a linear mixed-effects model (LMM). The model included a fixed intercept and fixed effects of Time (pre- vs post TTE), Trial (neutral vs sweet) and their interaction (Time × Trial). To account for repeated measures, the model included a per-participant random intercept.

The analysis revealed a significant main effect of Time, indicating a robust increase in ROF following the TTE task (F (1, 276) = 3926.32, p < .001). No significant main effect of Trial was observed (F (1, 276) = 0.073, p = .788) and the Time × Trial interaction was not significant (F (1, 276) = 0.000, p = 1.000), indicating that the increase in ROF from pre- to post-TTE did not differ between sweet and neutral conditions (see Table 5).

Together, these results confirm that the time-to-exhaustion task induced physical fatigue and that TTE duration, peak heart rate and perceived exertion did not differ between sweet and neutral conditions. Subsequent analyses focused on how this induced fatigue influenced participants’ judgment of predicted exertion during the observational task.

### 3.4 Observational RPE Bias

The primary aim of this analysis was to test whether the physical fatigue induced by the TTE task can influence the predictions of observed exertion in the video paradigm, and whether this is influenced by conditions (sweet and neutral) as well as whether prediction changes depending upon the running speed levels in the paradigm. Data were analysed using a linear mixed effects model. The mean (*M*) and standard deviation (*SD*) of the bias scores by trial and speed are displayed in Table 6.

**Table 6.** Bias scores at pre and post time points across all speeds in both trials.

|  | **Sweet** |  | **Neutral** |  |
| **Speed** | **Pre-Bias<br>(M±SD)** | **Post-Bias<br>(M±SD)** | **Pre-Bias<br>(M±SD)** | **Post-Bias<br>(M±SD)** |
|---|---|---|---|---|
| 4 Km/h | 0.79±1.08 | 1.18±1.27 | 0.98±1.07 | 1.20±1.06 |
| 8 Km/h | 2.12±2.08 | 2.61±1.40* | 2.40±1.53 | 3.00±1.67* |
| 10 Km/h | 1.36±1.38 | 1.71±1.95 | 1.68±1.22 | 1.88±1.30 |
| 12 Km/h | -1.43±1.14 | 2.29±1.86* | -1.02±1.47 | 1.76±1.44* |
| 14 Km/h | -1.89±1.57 | -1.27 ±1.84* | -1.77±1.51 | -1.05±1.57* |

**PreBias: - Bias score before the Time to Exhaustion trial**
**PostBias: - Bias score after the Time to Exhaustion trial**
**\*indicates a significant difference between PreBias and PostBias at the corresponding speed within the same trial (p<.05, Bonferroni-corrected, based on linear mixed effects model estimated marginal means**

The model included a fixed intercept and fixed effects of time (pre- vs post-TTE trial), speed (4-14 km/h), Trial (neutral vs sweet) and Sequence (order of trials), as well as their interactions. To account for the repeated measures structure of the data, the model included per-participant random intercepts and random slopes for time with an unstructured covariance matrix specified at participant level (See Table 7).

**Table 7.** Type III Tests of Fixed Effects from the Linear Mixed-Effects Model for Observational RPE Bias.

| **Effect** | **F** | **df** | **p** |
|---|---|---|---|
| **Speed** | 83.43 | 4, 260 | < .001 |
| **Time** | 115.65 | 1, 260 | < .001 |
| **Trial** | 1.13 | 1, 260 | .289 |
| **Sequence** | 1.04 | 1, 260 | .309 |
| **Speed × Time** | 36.19 | 4, 260 | < .001 |
| **Trial × sequence** | 12.69 | 1, 260 | < .001 |
| **Time × Trial × sequence** | 4.01 | 1, 260 | .046 |

**Results of a 2 (Time: pre, post) × 2 (Trial: sweet, neutral) × 5 (Speed: 4–14 km/h) × sequence linear mixed model on bias scores (observer RPE – observed RPE). Significant main effects were observed for Speed and Time, as well as significant interactions for Speed × Time and Trial × sequence. A three-way interaction (Time × Trial × sequence) was also significant**

The model revealed a significant main effect of time (F (1, 260) = 115.65, p < .001) and speed (F (4, 260) = 83.43, p < .001). No significant main effects were observed for Trial (F (1, 260) = 1.13, p = .289) or Sequence (F (1, 260) = 1.04, p = .309). The model also showed a significant time*speed interaction (F (4, 260) = 36.19, p < .001) indicating that the magnitude of pre- to post TTE changes in observational RPE bias differed across running speeds. In addition, a significant Trial * Sequence (F (1, 260) = 12.69, p < .001) and a Time*Trial* Sequence interaction (F (1, 260) = 4.01, p = .046) were identified, indicating that the trial order modulated bias levels and its change from pre- to post following the TTE Task (see Table 7).

Across both time points, the bias scores followed an inverted U-shaped pattern with the largest overestimations occurring at moderate speeds (8-10 km/h) and underestimations occurring at higher speeds (12-14 km/h). Following the TTE task, the entire bias curve shifted upwards indicating a general increase in the predicted exertion/effort levels when observing others across speeds (see Fig 3).

**Fig 3.**
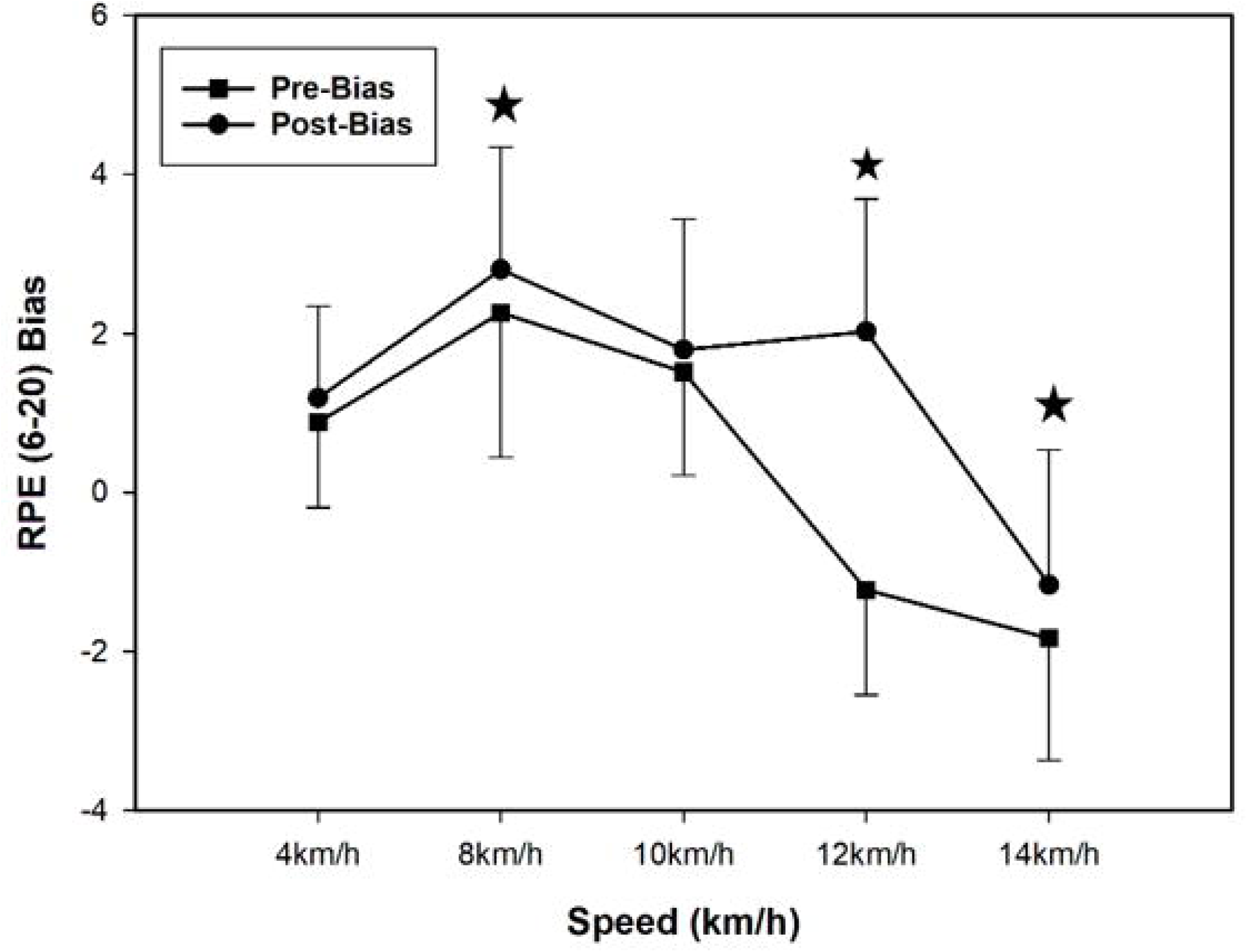
Change in RPE bias before (Pre-Bias) and after (Post-Bias) the Time to Exhaustion trial across running speeds. indicates significant increases in RPE bias from Pre-Bias to Post-Bias at the corresponding speeds, based on Bonferroni-adjusted simple-effects comparisons of estimated marginal means from a linear mixed-effects model: 8 km/h (p=.010), 12 km/h (p<.001), and 14 km/h (p=.002). Pre-Post differences were not significant at 4 km/h (p=.150) and 10 km/h (p=.188)

Follow-up simple-effects contrasts based on estimated marginal means were conducted to examine pre-post differences in observational RPE bias at each speed, with Bonferroni correction for multiple comparisons. Significant increase in observational bias from pre- to post TTE trial were observed at 8 km/h (mean difference = -0.54, 95% CI [-0.96, -0.13], p = .010), 12 km/h (mean difference = -3.25, CI [-3.66, -2.83], p < .001), and 14 km/h (mean difference = -0.67, 95% CI [-1.09, -0.26], p = .002). No significant pre-post differences were observed at 4 km/h (p =.150) and 10 km/h (p = .188) (See Fig 3). Additional Bonferroni-corrected estimated marginal means contrasts were conducted to analyse sequence-related effects. In Sequence 1 (sweet before neutral), observational RPE bias was significantly higher during the Neutral trial than the Sweet trial at Pre (*p* = .013) and Post (*p* = .003). However, in Sequence 2, when the sweet trial was administered second, there were no significant differences in at Pre (*p* = .748) but the prediction bias was significantly higher during the Sweet trial compared to Neutral trial at Post (*p* = .009) (See Fig 4).

**Fig 4.**
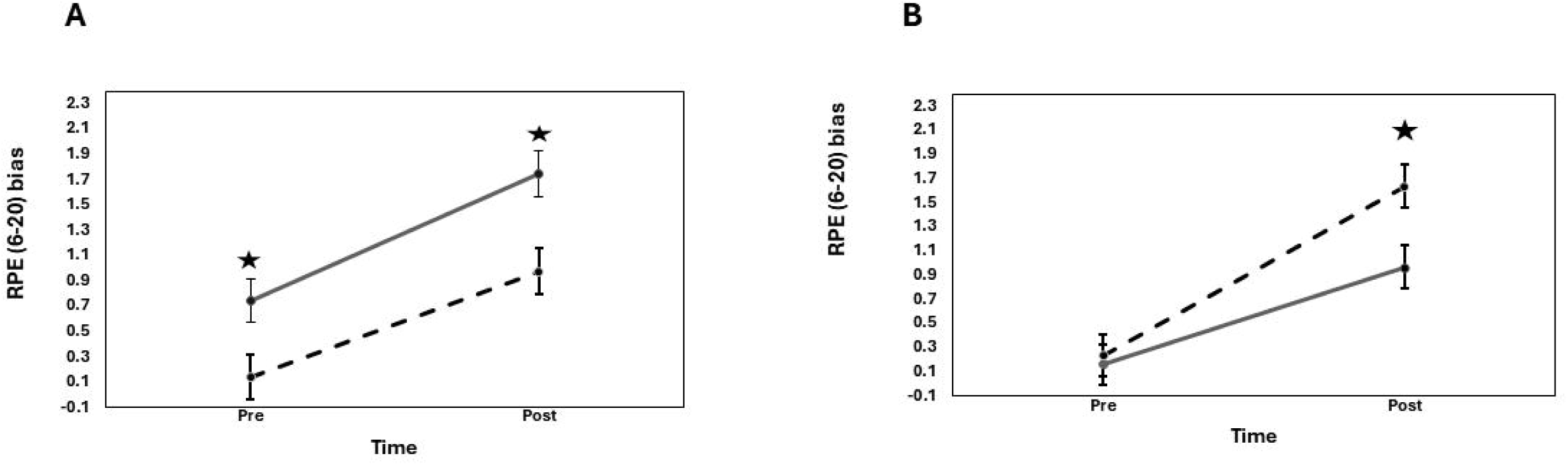
Estimated Marginal means and standard error (SE) of the RPE bias before (Pre) and after (Post) the Time to Exhaustion (TTE) trial for the Neutral (**―**) and Sweet (-------) trials in Sequences 1 (A) and 2 (B). Bonferroni-adjusted pairwise comparisons show significant differences in RPE bias at Pre and Post in Sequence 1 (p =.013; .003) and at Post in Sequence 2 (p = .009). There were no significant differences at Pre (p = .748) in Sequence 2

Together these findings support our first hypotheses that acute physical fatigue induced by the TTE increases predictions of observed exertion, reflected by an increase in observational RPE bias following the TTE task. In partial support of the second hypotheses, observational RPE bias was significantly lower during the sweet trial when it was administered before the neutral trial suggesting that reward-related effects were modulated by trial sequence.

### 3.5 Partial Least Squares Regression

The analyses aimed to determine whether interoceptive and metacognitive characteristics of the participants influence their prediction of observed exertion during the video paradigm and their subjective fatigue following the TTE task. In addition, the influence of interoceptive and metacognitive characteristics on performance in the TTE trials was investigated and reported in the supplementary file. To address these questions, partial least squares regression models were constructed for Pre-Bias, Post-Bias, Pre-ROF, Post-ROF and TTE. Each model included interoceptive and metacognitive indices, cardiovascular sensitivity measures, fatigue variables and running speed as predictors. Five latent factors were extracted in each model, and model performance was evaluated using cumulative R^2^ and adjusted R^2^. Interpretation across all models focused on the first latent factor which accounted for the largest proportion of explained variance. Block-wise decomposition of the first latent factor was conducted to determine domain-level structural and predictive contributions across outcomes. Finally, since PSLR extracts latent components to address multicollinearity, inferential testing was conducted where component scores were entered into a multiple linear regression model with 5,000 bootstrap resamples to obtain robust standard errors and 95% confidence intervals (Table7).

#### 3.5.1 Pre-Bias

A partial least squares regression analysis revealed three latent components that accounted for 59.0% of the variance in the Pre-Bias (RPE bias values before the TTE trial) (R² = .59, adjusted R² = .585). The first component explained the highest share of variance at 42.4%, while the second and third components explained an additional 5.9% and 10.7% of the variance respectively and were retained for interpretation. Subsequent components explained minimal additional variance (<10%) and did not improve model explanation and hence were excluded from any further interpretation. For details see supplementary file.

Block-wise decomposition of X-squared loadings demonstrated the first latent structure was primarily structured by running speed variables (71%) with substantially smaller contributions from interoceptive awareness (14.6%) and metacognition (14.0%) and negligible contributions from interoceptive sensitivity (0.5%) and ratings of fatigue (ROF) prior to exercise (0.15%) (see Table 8).

**Table 8.** Block-wise decomposition of the first latent component in Pre-Bias, Post-Bias, Pre-ROF, and Post-ROF.

| **Outcome** | R² (LC1) | B | *t* | p | Block | Structural Contribution (%) |
|---|---|---|---|---|---|---|
| **Pre-Bias** | 42.4% | 1.275 | 17.308 | <.001 | Speed | 71.1 |
|  |  |  |  |  | **Interoceptive Awareness**<br>[Noticing, Not-Distracting, Not-Worrying, Attention Regulation, Emotional Awareness, Self-Regulation, Body Listening, Trust] | 14.0 |
|  |  |  |  |  | **Metacognition**<br>[Positive Beliefs about Worry, Negative Beliefs about Uncontrollability, Cognitive Confidence, Need to Control Thoughts, Cognitive Self-Consciousness] | 14.3 |
|  |  |  |  |  | **Sensitivity**<br>[Cardio-Activation, Cardio-Deactivation] | 0.4 |
|  |  |  |  |  | Fatigue | 0.15 |
| **Post-Bias** | 25.9% | 1.106 | 11.982 | <.001 | Speed | 45.5 |
|  |  |  |  |  | **Interoceptive Awareness**<br>[Noticing, Not-Distracting, Not-Worrying, Attention Regulation, Emotional Awareness, Self-Regulation, Body Listening, Trust] | 26.7 |
|  |  |  |  |  | **Metacognition**<br>[Positive Beliefs about Worry, Negative Beliefs about Uncontrollability, Cognitive Confidence, Need to Control Thoughts, Cognitive Self-Consciousness] | 16.9 |
|  |  |  |  |  | **Sensitivity**<br>[Cardio-Activation, Cardio-Deactivation] | 2.5 |
|  |  |  |  |  | Fatigue | 8.3 |
| **Pre-ROF** | 29.4% | .582 | 11.439 | <.001 | **Interoceptive Awareness**<br>[Noticing, Not-Distracting, Not-Worrying, Attention Regulation, Emotional Awareness, Self-Regulation, Body Listening, Trust] | 29.0 |
|  |  |  |  |  | **Metacognition**<br>[Positive Beliefs about Worry, Negative Beliefs about Uncontrollability, Cognitive Confidence, Need to Control Thoughts, Cognitive Self-Consciousness] | 25.7 |
|  |  |  |  |  | **Demographic/Physio**<br>[sex, Power, VO<sub>2max</sub>, Age] | 29.1 |
|  |  |  |  |  | **Sensitivity**<br>[Cardio-Activation, Cardio-Deactivation] | 16.2 |
| **Post-ROF** | 34.7% | .814 | 14.568 | <.001 | **Metacognition**<br>[Positive Beliefs about Worry, Negative Beliefs about Uncontrollability, Cognitive Confidence, Need to Control Thoughts, Cognitive Self-Consciousness] | 39.9 |
|  |  |  |  |  | **Interoceptive Awareness**<br>[Noticing, Not-Distracting, Not-Worrying, Attention Regulation, Emotional Awareness, Self-Regulation, Body Listening, Trust] | 31.1 |
|  |  |  |  |  | **Demographic/Physio**<br>[sex, Power, VO<sub>2max</sub>, Age] | 11.5 |
|  |  |  |  |  | **Sensitivity**<br>[Cardio-Activation, Cardio-Deactivation] | 7.2 |
|  |  |  |  |  | Baseline Fatigue | 10.3 |

**LC1-> Latent Component 1**
**Pre-Bias-> Observational bias prior to TTE task**
**Post-Bias-> Observational bias post the TTE task**
**Pre-ROF-> Rating of Fatigue prior to the TTE task**
**Post-ROF -> Rating of Fatigue post the TTE task**

Analysis of the variable importance further supports this pattern, with (SPEED; 8 km/h, 10 km/h, and 12 km/h consistently exceeding the VIP > 1 threshold across components, highlighting their central role in predicting RPE bias before the TTE trial. In contrast, metacognition, interoceptive awareness, sensitivity, and ROF variables remained below this threshold, indicating limited influence in the pre-bias condition.

Loadings from the first component show that low and moderate running speeds (4-10 km/h) have a positive association with Pre-Bias while higher speeds (12 km/h) demonstrated a significant negative association, suggesting a shift in perceptual bias at higher intensities.

#### 3.5.2 Post-Bias

A partial least squares regression (PLSR) model retained three latent components, explaining 48.5% of the variance in the Post-Bias (RPE bias after TTE) (R² = .485, adjusted R² = .479). The first component accounted for 25.9% of the variance, with the second and third components contributing an additional 10.8% and 11.7%, respectively. Subsequent components were excluded as they added minimal explanatory value (<10%). For details, see supplementary file.

Unlike the pre-bias condition, block-level decomposition of X-squared loadings revealed a more balanced contribution across predictor domains. While speed variables remained important (45.5%) but were no longer overwhelmingly dominant.

There were increased contributions from interoceptive awareness (26.7%), metacognition (16.9%) and post-exercise fatigue ratings (8.3%). Contributions from interoceptive sensitivity were minimal (2.5%) (see Table 8).

Analysis of variable significance supports this transition, with Speed (8 km/h, 10 km/h, 12 km/h) continuing to be significant (VIP > 1). However, metacognition variables (NeedToControlThoughts and CognitiveSelfConsciousness) approach the VIP > 1 mark, while interoceptive awareness (NotDistracting) and ROF (post-exercise fatigue) variables surpass this threshold, confirming the heightened role of cognitive, interoceptive and fatigue processes in RPE bias alterations following the TTE task.

Loadings from the first component indicated that moderate speed (8 km/h) showed a strong positive association with Post-Bias (0.698), whereas a lower speed (4 km/h) showed a negative association (−0.457). In addition, metacognition (CognitiveSelfConsciousness) and ROF variables demonstrated moderate negative loadings, namely −0.402 and −0.362 respectively, while interoceptive awareness (NotDistracting) showed a moderate positive loading 0.451.

The findings indicate that compared to Pre-Bias, the Post-Bias model reflects a greater involvement of interoceptive and metacognitive characteristics of the participants as well as their fatigue levels for the RPE bias after TTE trial.

To see if these differences reflected a meaningful re-organization of the underlying latent structure, we conducted a formal comparison of the first latent component between Pre- and Post-Bias conditions.

#### 3.5.3 Comparison of Latent Structure Between Pre- and Post-Bias Conditions

The block-wise decomposition and the first latent component characteristics of Pre-Bias and Post-Bias models are summarized in Table 8. To evaluate if the latent structure of the first component varied between Pre- and Post-Bias conditions, a permutation-based similarity analysis was conducted on the first latent component derived from separate PLSR models.

The similarity between pre- and post-bias loading vectors for the first latent component was quantified using a Pearson correlation coefficient (observed similarity: *r* = 0.422). This value was then compared against a null distribution generated from 10,000 permutations (mean similarity = 0.675). The p-value (*p* = 0.09) was calculated as the proportion of permuted similarity values that were less than or equal to the observed similarity, indicating the chance of obtaining a similarity value as low as the observed under the null hypothesis of no change in the latent structure.

The result suggested that there were no significant differences in the overall latent structure between Pre- and Post-bias conditions. A lower-than-expected observed similarity value when compared to the mean of the permutation distribution suggests a tendency towards reduced similarity.

#### 3.5.4 Pre-ROF

A partial least squares regression (PLSR) model identified two latent components, which together accounted for 34.5% of the variance in Pre-ROF (Ratings of Fatigue before TTE trial) (R² = .345, adjusted R² = .340). The first component represented 29.4% of the variance. The second component was retained as it provided a meaningful improvement in overall model fit (5.1%). Subsequent components were excluded as they did not substantially improve the explanatory power of the model. For details see Supplementary File.

Block-wise decomposition of X-squared loadings indicate a broadly distributed predictor structure. Interoceptive awareness accounted for 29.0% of the component structure, demographic/physiological variables (sex, Power, VO_2max_, age) 29.1%, metacognition contributed 25.7% and interoceptive sensitivity contributed 16.2% (see Table 8).

Analysis of variable importance indicate that interoceptive awareness (Trust, AttentionRegulation, BodyListening, and NotWorrying) and metacognitive (CognitiveSelfConsciousness) variables were key contributors, with, in addition to sensitivity (CardioActivation) and gender, surpassing the VIP > 1 threshold. Conversely, performance-related factors (Power, VO max, Age) showed lesser significance (VIP < 1), suggesting a diminished role in predicting perceived fatigue.

Loadings from the first latent component reveal that sex, sensitivity (CardioActivation) and metacognition (LackOfCognitiveConfidence ) exhibited moderate negative loadings (-0.533, -0.419 and -0.365 respectively). A moderate positive loading was seen in interoceptive awareness (Trust) (0.346).

The findings suggest that the primary latent structure in pre-exercise fatigue perception is a distributed structure driven by interoceptive, physiological and metacognitive factors.

#### 3.5.5 Post-ROF

A partial least squares regression (PLSR) model identified two latent components, which together accounted for 45.5% of the variance in the Post-ROF (Ratings of Fatigue after TTE trial) (R² = .455, adjusted R² = .451). The first component represented 34.7% of the variance, while the second component added another 10.8%. Later components were excluded due to their negligible contribution to explanatory power. For details see Supplementary File.

Block-wise decomposition of X-squared loadings indicated the variance in the first latent component was primarily structured by metacognition (39.9%) and interoceptive awareness (31.1%). Smaller contributions were seen from physiological variables (11.5%), baseline fatigue (10.3%) and interoceptive sensitivity (7.2%) (see Table 8).

This is supported by analysis of variable importance which showed that metacognitive (PositiveBeliefsAboutWorry, NeedToControlThoughts) interoceptive awareness (NotDistracting, AttentionRegulation), sensitivity (CardioDeactivation), power and baseline fatigue scores (Pre-ROF) were key contributors, surpassing the VIP > 1 threshold. Interestingly certain other demographic/physiological factors (sex, age, VO_2max_) demonstrated relatively lesser importance (VIP < 1).

A look at the loading structure in the first lateral component showed that metacognition (PositiveBeliefsAboutWorry and NeedToControlThoughts) had moderate negative loadings (−0.542 and −0.423 respectively) while interoceptive awareness (AttentionRegulation; 0.362) and baseline fatigue (0.368) showed moderate positive loadings. An additional moderate negative loading was also observed for awareness (NotDistracting; 0.360).

Taken together, these findings indicate that post exercise fatigue is predominantly influenced by the metacognitive and interoceptive characteristics of the participants and baseline fatigue.

## 4. Discussion

Our first hypothesis assumed that perception of acute severe fatigue induced by a time to exhaustion trial would shift the prediction of exertion levels for observed exercising individuals to higher levels. Indeed, our outcomes show a highly significant time effect for exertion bias showing an increase in exertion bias towards higher levels after the TTE trials with concomitant high fatigue levels, confirming our first hypothesis. This suggests that a scaled prediction of the internal state of another person, being the exertion level of an observed individual, is not performed independently of the internal state of the predicting individual.

Generally, decisions to work at a certain effort level are thought to be a result of cost-reward calculations where the reward is discounted by the effort for obtaining it [55,56] and it is suggested that the evaluation of reward is affected by fatigue in a dynamic way with recoverable and unrecoverable components [57] . However, Hogan et al. [58] showed that choice selection for higher risk for high effort task is reduced by fatiguing a small muscle group (forearm muscles). They suggested that acute fatigue alters choice behaviour due to a change of effort cost evaluation towards higher values. While choice behaviour must implement predictions of interoceptive consequences, it is unclear whether the implementation of predictions about the future is a conscious act. Indeed, this could be achieved by a conscious cognitive processes using internal state information i.e. fatigue level for predicting probability for successful performance of a task on a certain effort level and using the altered own physical capacity reflected by interoceptive information as new reference point for future actions. However, in our paradigm, avoiding own motor planning and performing a motor task, the prediction of exertion of an observed action of another person should reveal a general principle of the cognitive system for using interoceptive state information for predicting an internal modality of an observed individual. We assume that this process is not consciously performed using interoceptive state information of the observer for the prediction of the internal state of another person being an illogical strategy. Moreover, our results may also reveal that cognitive processes regarding modalities which are usually perceived internally, being interoceptive, are using simulations of interoceptive consequences of an observed action and therefore will include internal state information for the predictions. Indeed, these findings could be understood as an example for ‘grounded’ cognition where the cognitive process of judgment/prediction of an external stimulus simulates the process by using interoceptive experience/knowledge in connection with brain areas which are usually activated when experiencing interoceptive signals performing the same or similar actions as the observed. Examples of ‘grounded’ cognition are shown on various modalities and expand to many areas of cognitive science including reinforcement, emotion, motivations etc. [43,59,60].

In relation to chronic fatigue, our recent study [22] showed that individuals with chronic fatigue presented a significantly higher exertion bias compared to healthy individuals. Chronic fatigue individuals’ exertion bias variance was explained by their trait fatigue levels while this was not being detected in healthy controls. Integrating the findings of our former study with our present study, outcomes suggest that the process which leads to a shift in exertion bias can be stimulated by acute fatigue (ROF measure) in healthy individuals and high trait fatigue (FAS measure) in individuals with chronic fatigue. Therefore, as it seems, the prediction of the exertion levels of an observer is influenced by the acute fatigue experience which is low at baseline in healthy individuals but high in individuals with chronic fatigue. The shift in exertion bias is transient in healthy individuals, no sequence effect was found between trials, showing that the exertion bias depends on the acute state of interoceptive signals which are experienced as fatigue. However, if the experience of fatigue is highly connected to predictions of interoceptive signals [32], it is likely that chronic fatigue individuals are misguided by strongly biased predictions about interoceptive consequences of actions. Indeed, the exertion bias in chronic fatigue individuals in our recent study [22] is matching the shifted level induced by an acute bout of fatigue in healthy individuals (chronic fatigue *d* = 0.48 [22]; *d*=0.51 (healthy, this study). This suggests that the simulation of the experience of an exhausting action during the observation as part of the cognitive process for prediction of the external action might use interoceptive state variables which are altered in acute fatigue as well as chronically in chronic fatigue. Because during prediction, without planning and action of the participants in our video paradigm, any afferent sensory signals and their amplification cannot contribute to the effects on exertion bias levels, it must follow that the prediction should be based on a simulation of the interoceptive experience and that altered activity of brain areas reporting interoceptive states [58] should partake in the process of prediction. Consequently, our findings are emphasizing the role of experienced interoceptive states i.e., fatigue for prediction of interoceptive consequences of actions. Indeed, theoretical frameworks of the metacognitive theory of dyshomeostasis [14] and co-conditioning theory of chronic fatigue [12] are pointing towards learning processes altering predictions and perceptions of interoceptive modalities encompassing fatigue, as well as metacognitive processes.

If the connection between the results for exertion bias in our video paradigm and fatigue experience is meaningful, we would expect that the way an individual experiences interoceptive signals and metacognitive thoughts should influence the exertion bias level outcomes in our experiments. While we do not have any information about interoceptive perceptions of the participants apart from the ratings of fatigue during the video paradigm, we assumed that the general awareness and intensity of interoceptive experiences reported by the Multidimensional Assessment of Interoceptive Awareness [38] and the Three Domain Interoceptive Sensations [37] questionnaires, as well as for the metacognitive thoughts captured by the MCQ-30 questionnaire [40] would contribute to the exertion bias variance of our results, according to our third hypothesis. In addition, the awareness and intensity of interoceptive experiences should also contribute to the experience of fatigue levels, showing a dual contribution in the way we interpret interoceptive signals for the experience of fatigue as well as for predictions of exertion in other individuals. Indeed, in confirmation of our third hypothesis, our PLSR models show that interoceptive awareness and metacognitive thoughts are significantly contributing to the variance of exertion bias with increasing contribution after the TTE trials in the state of high fatigue. Moreover, interoceptive awareness and metacognitive thoughts are also significantly contributing to the variance of state fatigue levels, particularly in the high fatigue state after TTE trials. Outcomes are in support of the metacognitive theory of dyshomeostasis of chronic fatigue [14] and co-conditioning theory of chronic fatigue [12] but also for the EPIC model [32] suggesting that model predictions of interoceptive signals are influenced by acute states but also by former experiences which may be reflected by the way individuals reported in the interoceptive and metacognitive questionnaires.

Our second hypothesis assumed that the trials with sweet fluid application would reduce the prediction in ratings of observed exertion levels. If the cognitive process of predicting the exertion level of an observed individual is performed as a simulation by using interoceptive experiences (acute and memorised), sweet rewards should be integrated into the predictions for observed exertion together with interoceptive information with and without acute fatigue. The integration of rewards into the evaluation should lead to lower levels in central prediction of exertion and consequently decrease in exertion bias for the observed tasks. Our outcomes show that no main trial effect was observed, revealing that the sweet reward is not integrated under all conditions of our experiments. However, a highly significant interaction between trial and sequence was detected. Exertion bias was indeed lower under sweet condition compared to neutral condition if the participants were exposed to the trial under sweet condition first (sequence 1). This suggests that the integration of the sweet reward is taking place only under naïve conditions when there were no former exposure and experience of the task before. Consequently, if participants performed the neutral task in sequence 1, they already formed a pattern for simulation of interoceptive information based on acute and experienced signals for the performance of the task, which did not include the sweet reward. Therefore, this suggests that the sweet reward in sequence 2 is not part of the simulation and had consequently no influence on the exertion bias levels. However, after the TTE trial, the results showed that the sweet trial had a significantly higher RPE bias than the neutral trial (sequence 2). The inclusion of sweet reward in the context of fatigue, after the task had been learned in neutral condition, may have led to a contrasting effect with focus on fatigue signals and concurrent higher-level evaluation of exertion bias in the paradigm. The finding could be interpreted as expectation violation leading to increased cognitive updating and concurrent greater exertion bias [61]. Moreover, interestingly, former literature [62] showed that people retrospectively re-estimated their effort higher when rewarded before effort estimation. This bias was high for contingent rewards (high rewards with high effort tasks). The effect towards higher RPE bias in sweet trial in sequence 2 might reflect this tendency to apply higher exertion/effort levels to the availability of reward. Indeed, if this mechanism would also apply to sequence 1 results, the outcomes would show the opposite what was found; the sweet reward would lead to a consistently higher RPE bias than of the neutral trial.

We know from other work that selection of exercise load can be influenced by sweet rewards if evaluative conditioning is performed with numerous repeats of the conditioning trials [42] . In the study, participants selected higher effort/load freely selected after evaluative conditioning with sweet solutions during training showing that interoceptive evaluations could be influenced by sweet rewards. Moreover, animal experiments with conditioning experiments using sweet rewards show that numerous repeats of the conditioning process are necessary for influencing behaviour [63–65]. This suggests that a change of a cognitive process involving a simulation of interoceptive data is not easily updated and other modalities i.e., sweet rewards are not integrated if the task is already learned. However, our findings support our second hypothesis in principle showing that occurring interoceptive stimuli which are not directly related to the interoceptive modality experience of exhaustion, if the task would have been performed by the observer, can be integrated in the simulation for predicting the interoceptive experience i.e., the exertion level, of an observed individual.

Our study has several limitations; firstly, we have not measured interoceptive experiences apart from acute fatigue and used trait questionnaires for interoceptive awareness and metacognitive thoughts that are using items which are capturing the neutral to negative range for the interoceptive experience and metacognitive thoughts, therefore, reducing the range of reports for possible experiences of individuals. It would be certainly good to measure also the positive awareness of interoceptive experiences as well as metacognitive thoughts in populations. In addition, our used population is young and healthy due to the physical demand during the experiments; therefore, the outcomes cannot be generalised to other populations i.e., clinical populations. Moreover, PLSR analysis reveals which variables contribute to the latent predictor structures associated with outcome variables, but it is not a causative analytic. Therefore, the increased contribution of interoceptive awareness, metacognition for outcomes is evidence of associations rather than an underlying mechanistic influence. Secondly, we have not performed an fMRI study for detecting the brain areas which are activated during the prediction of exertion of observed individuals. Therefore, findings of the current study suggesting a ‘grounded’ cognition process during the task performance are indirect. Former work using fMRI on fatigue representation and choice behaviour had highlighted particularly the insula area and ACC [58] but also fronto-striatal system [57]. However, we recently have performed an fMRI study using our video paradigm and outcomes are in strong support of our interpretation and the involvement of insula and ACC in evaluation of effort levels during predictions (manuscript in preparation).

## 5. Conclusion

In summary, our study shows that interoceptive states, i.e., acute fatigue, influence the prediction of exertion levels for an observed individual in healthy participants. The awareness of interoceptive signals and their evaluation, as well as the way they are interpreted by metacognitive processes are contributing to the predictions of exertion levels as well as acute fatigue perception, revealing that former learned experiences contribute to the cognitive process for evaluation and perception of fatigue and exertion levels. Moreover, the influence of sweet reward being influential for the prediction of observed exertion levels but only if the reward is combined with the video paradigm in sequence 1, shows that also other interoceptive modalities, rather than the expected ones connected with the physical work, can be integrated into the evaluation of observed exertion levels. Our outcomes are in line with the assumption that our investigated prediction of observed exertion levels using simulations of learned and acute experienced interoceptive information for the cognitive process for the predictions, in line with the ‘grounded’ cognition theories [43,59]. Moreover, the results show that acute fatigue levels influence prediction of exertion levels for observed individuals, which in connection to our findings in individuals with chronic fatigue [22], support theories of chronic fatigue highlighting learning processes for the explanation of chronic fatigue i.e., co-conditioning theory of fatigue [12] as well as metacognitive theory of dyshomeostasis of chronic fatigue [14].

## Funding

This research received no specific grant from any funding agency in the public, commercial, or not-for-profit sectors.

## Conflict of Interest

The authors declare no conflicts of interest

## Data Availability

The anonymised data supporting the findings of this study are available at 10.5281/zenodo.23558891

## Declaration of generative AI and AI-assisted technologies in the manuscript preparation process

ChatGPT (Open AI) was used to assist in the development of an R code for a permutation-based comparison of the Pre-Bias and Post-Bias latent loading structures, an inferential analysis not available in SPSS. The code and all the resulting outputs were reviewed by the authors. Where the code reproduced the analysis also conducted in SPSS, the outputs agreed to at least three decimal places. The specific ChatGPT model/version is not recorded. The authors take full responsibility for the analysis, its interpretation and the content of this manuscript.

---

S1 File. Full results of partial least squares regression analysis

## Notes

https://doi.org/10.5281/zenodo.23558890

### Competing Interest Statement

The authors have declared no competing interest.

