## Supplementary file for "“We don’t see things as they are, we see them as we are”: Acute Fatigue and the Roles of Interoception, Metacognition and Reward in Observational Predictions of Exertion"

**Supplementary File S1. Block distribution of second and third latent components.**

To explore further insights into the structure of the PLSR models, block level decomposition of explained Y-variance was examined across latent components. Predictor variables were grouped into conceptual domains, including interoceptive awareness (MAIA), metacognition (MCQ), interoceptive sensitivity, speed and fatigue-related measures.

**Pre-Bias: Block distribution of second and third latent components**

**Second latent component**

The block-level analysis of the explained Y-variance shows that interoceptive awareness is the primary contributor, accounting for 64.35% of the explained variance. Following this, metacognitive processes accounted for 21.73%, and interoceptive sensitivity contributed 10.76%. In contrast, speed variables had a minimal contribution at 3.16%, while fatigue-related measures were almost negligible at 0.004%. This indicates that the second latent component is predominantly driven by interoceptive factors, with substantial contributions from metacognitive processes, and small to minimal inputs from observable task parameters like speed or fatigue-related elements.

**Third latent component**

The third latent component showed a dominant contribution from interoceptive awareness, which accounted for 53.99% of the explained variance. This was followed by speed domains at 22.18%, and metacognitive processes at 14.42%. Contributions from interoceptive sensitivity were relatively minor at 9.33%, whereas fatigue-related measures had a minimal contribution of 0.08%.

This distribution shows that, like the first second component, the third component is driven by interoceptive awareness but here, there is a substantial contribution of speed variables followed by metacognitive processes. This suggests a possible re-integration of external and observable task parameters with internal cognitive evaluation processes in in the judgment of RPE bias (See Table 1).

| Table 1. Block-wise Contribution (%) to Latent Component (Pre-Bias) | | |
| --- | --- | --- |
| Predictor Domain | **Component 2 (%)** | **Component (%)** |
| Interoceptive Awareness (MAIA) | 64.35 | 53.99 |
| Speed | 3.16 | 22.18 |
| Metacognition (MCQ) | 21.73 | 14.42 |
| Interoceptive Sensitivity | 10.76 | 9.33 |
| Fatigue Measures | 0.004 | 0.08 |
| MAIA -> Multidimensional Aspect of Interoceptive Awareness (2) Questionnaire  MCQ -> Metacognition Questionnaire | | |

**Post-Bias: Block distribution of second and third latent components**

**Second latent component**

The second latent component was primarily influenced by interoceptive awareness, accounting for 73.01% of the explained variance. Contributions from interoceptive sensitivity (14.29%) and metacognitive processes (9.26%) were relatively much smaller. Interestingly speed variables had a minimal contribution (3.39%), and fatigue-related measures were negligible (0.05%).

**Third Latent Component**

Like the second component, the third latent component was also dominated by interoceptive awareness (55.89%) but had a more distributed contribution profile. Speed variables accounted for 20.18%, followed by metacognition at 16.44%. In contrast, contributions from interoceptive sensitivity (5.53%) and fatigue measures (1.96%) were to a much lesser extent.

Across both components, interoceptive awareness stood out as the primary contributor, but while the second component reflected a highly concentrated profile, the third suggested a modest reintegration of speed and metacognitive processes (See Table 2).

| Table 2. Block-wise Contribution (%) to Latent Components (Post-Bias) | | |
| --- | --- | --- |
| Predictor Domain | **Component 2 (%)** | **Component 3 (%)** |
| Interoceptive Awareness (MAIA) | 73.01 | 55.89 |
| Speed | 3.39 | 20.18 |
| Metacognition (MCQ) | 9.26 | 16.44 |
| Interoceptive Sensitivity | 14.29 | 5.53 |
| Fatigue Measures | 0.05 | 1.96 |
| MAIA -> Multidimensional Aspect of Interoceptive Awareness (2) Questionnaire  MCQ -> Metacognition Questionnaire | | |

**Pre-ROF: Second latent component**

The block-level decomposition of the explained Y-variance indicated a distributed contribution across various predictor domains. Metacognitive processes accounted for 51.34% of the explained variance, followed by interoceptive awareness at 23.97%, followed by interoceptive sensitivity at 15.99%. The contributions from demographic variables (age, sex, power, V02_max_) was relatively smaller (8.69%). The pattern indicates a highly dominant contribution of metacognition in the second latent component followed by interoceptive awareness and sensitivity.

| Table 3. Block-wise Contribution (%) to Second Latent Component (Pre-ROF) | |
| --- | --- |
| Predictor Domain | **Contribution (%)** |
| Interoceptive Awareness (MAIA) | 23.97 |
| Metacognition (MCQ) | 51.34 |
| Interoceptive Sensitivity | 15.99 |
| Demographics (age, sex, Power, V02_max_) | 3.54 |
| MAIA -> Multidimensional Aspect of Interoceptive Awareness (2) Questionnaire  MCQ -> Metacognition Questionnaire | |

**Post-ROF: Second Latent Component**

Unlike Pre-ROF, block-level breakdown of the explained Y-variance interoceptive awareness to be the most dominant factor, representing 48.91% of the explained variance. This was followed by metacognitive processes at 31.91%, while interoceptive sensitivity contributed 10.05%. Demographic factors accounted for 6.01%, and pre-ROF made a smaller contribution of 3.13%. This trend indicates that the second latent component was mainly defined by internal cognitive processes like interoceptive awareness and metacognition, rather than by demographic or fatigue-related factors (See Table 4).

| Table 4. Block-wise Contribution to Second Latent Component (Post-ROF) | |
| --- | --- |
| Predictor Domain | **Contribution (%)** |
| Interoceptive Awareness (MAIA) | 48.91 |
| Metacognition (MCQ) | 31.91 |
| Interoceptive Sensitivity | 10.05 |
| Demographics (age, sex, Power, V02_max_) | 6.01 |
| Fatigue / Pre-ROF | 3.13 |
| MAIA -> Multidimensional Aspect of Interoceptive Awareness (2) Questionnaire  MCQ -> Metacognition Questionnaire | |

**TTE PLSR**

A partial least squares regression (PLSR) model identified two latent components, which together accounted for 60.4% of the variance in the outcome (R² = .604, adjusted R² = .601). The first component explained 48.7% of the variance, while the second component added 11.7%. Later components were omitted due to their negligible contribution to additional variance. For details see the Supplementary File.

Block-wise decomposition of X-squared loadings indicated that the first latent factor was predominantly structured by demographic/physiological variables, particularly VO_2_max and power output (62%). Smaller contributions were made by metacognition (16.7%), interoceptive awareness (14.2%), interoceptive sensitivity (6.0%) and fatigue (1.5%).

This was further supported by variable importance projection parameters which showed that the main contribution came from performance-related factors such as Power and VO₂max. Further contributions came metacognition (LackOfCognitiveConfidence) and interoceptive awareness (Trust) (VIP > 1). A minor contribution also came from Noticing (awareness) that approached this threshold.

The loadings from the first latent component showed that power and VO₂max exhibited strong positive loadings (0.632 and 0.531 respectively), signifying their primary roles in TTE. Minor positive and negative loadings were exhibited by metacognition (LackOfCognitiveConfidence; 0.367), sensitivity (CardioActivation; 0.257) and interoceptive awareness (SelfRegulation; −0.246).

Taken together, these findings indicate time to exhaustion is mainly driven by physiological capacity, with secondary contributions from metacognitive and interoceptive factors, suggesting a latent structure that is primarily based upon performance variables (see Table 9)

| Table 9. Block-wise decomposition of the first latent component in TTE | | | | | | |
| --- | --- | --- | --- | --- | --- | --- |
| TTE | 48.7% | 2.894 | 20.917 | <.001 | **Demographic/Physio**  [sex, Power, VO_2_max, Age] | 61.5 |
|  |  |  | | | **Metacognition**  [Positive Beliefs about Worry, Negative Beliefs about Uncontrollability, Cognitive Confidence, Need to Control Thoughts, Cognitive Self-Consciousness] | 16.7 |
|  |  |  | | | **Interoceptive Awareness**  [Noticing, Not-Distracting, Not-Worrying, Attention Regulation, Emotional Awareness, Self-Regulation, Body Listening, Trust] | 14.2 |
|  |  |  | | | **Sensitivity**  [Cardio-Activation, Cardio-Deactivation] | 6.0 |
|  |  |  | | | Fatigue | 1.5 |
| LC1-> Latent Component 1  TTE -> Time to Exhaustion | | | | | | |

**TTE: Block distribution of second and third latent components**

**Second Component**

Block-level decomposition of the explained Y-variance revealed metacognitive processes to be the main contributor, representing 43.34% of the explained variance. Following this, interoceptive awareness accounted for 36.63%, while interoceptive sensitivity contributed 11.54%, fatigue-related measures added 5.81%, and demographic variables made a smaller contribution of 2.68%. The data pattern suggests that the second latent component primarily embodies a cognitive–interoceptive framework, with a significant focus on metacognitive processes, substantial contributions from interoceptive awareness, and minor contributions from fatigue and demographic factors.

**Third Component**

The third latent component exhibited a similar metacognition-dominated profile, with metacognitive processes accounting for 46.37% of the explained variance. Significant contributions also came from interoceptive awareness (22.35%) and demographic variables (21.04%), while fatigue-related measures (5.63%) and interoceptive sensitivity (4.61%) had smaller contributions. This distribution highlights the significant role of demographic factors alongside interoceptive awareness and metacognition in the third component, indicating a broader integration of individual differences and cognitive appraisal processes in accounting for variability in TTE (See Table 5).

| Table 5. Block-wise Contribution to Second and Third Latent Components (TTE) | | |
| --- | --- | --- |
| Predictor Domain | **Component 2 (%)** | **Component 3 (%)** |
| Metacognition (MCQ) | 43.34 | 46.37 |
| Interoceptive Awareness (MAIA) | 36.63 | 22.35 |
| Interoceptive Sensitivity | 11.54 | 4.61 |
| Fatigue Measures | 5.81 | 5.63 |
| Demographics (age, sex, Power, V02_max_) | 2.68 | 21.04 |
| MAIA -> Multidimensional Aspect of Interoceptive Awareness (2) Questionnaire  MCQ -> Metacognition Questionnaire | | |
